# Gaming or practice? A lifespan study of a hidden-object game

**DOI:** 10.64898/2026.12.05.771643

**Authors:** Jakob Dötter, Sergio Agnoli, Gunter Kreutz, Christian Stein, Radwa Khalil

## Abstract

Casual video games are widely promoted for their cognitive benefits, but evaluations often lack adequate control conditions. In this preregistered controlled study, 150 adults aged 18 to 81 years either played a commercial hidden-object video game or read on screen for 70 to 90 minutes per week over four weeks. Analyzed alone, the gaming group improved on six of eleven cognitive and creative outcomes. However, none of these gains exceeded those in the reading group: the multivariate effect was not significant, and equivalence tests excluded moderate or larger effects for ten of the eleven outcomes. In 295 recordings with a portable electroencephalography headband, frontal aperiodic activity and signal complexity changed differently between the groups, mainly at retest after reading. This difference was robust across ten analysis specifications but was unrelated to behavioral change. Without an active control condition, gains shared with reading would have been attributed to gaming.

## Introduction

Population aging has intensified the search for accessible activities that preserve cognitive function. Age-related declines in processing speed and executive control can restrict everyday functioning and independence (*1*). Given that brain aging varies substantially across individuals and populations, interventions should be evaluated across the adult lifespan rather than within narrow age bands (*2*). Video games are among the most widespread leisure activities across all ages and have received attention as potential tools for cognitive enhancement (*3*). However, commercial claims regarding cognitive benefits have often exceeded the available evidence, and recent syntheses find little evidence of far transfer from cognitive training (*4, 5*).

Most evidence for cognitive enhancement through gaming is derived from action video games, which provide moderate benefits for perception, top-down attention, and spatial cognition (*6*). These benefits may result from more efficient filtering of noisy input (*7*). In older adults, multitasking and strategy games have been shown to improve cognitive control (*8, 9*). Meta-analyses indicate small-to-moderate benefits from video-game and computerized training (*6, 10*). However, far transfer effects are small or absent when study quality, active control conditions, and expectation effects are considered (*5, 11, 12*).

It remains unclear whether these benefits extend to casual, non-action games commonly played by adults and older adults. Hidden-object games, a casual game genre (*13*), serve as an informative test case because their core mechanic, serial visual search of cluttered scenes under time pressure, engages selective attention, distractor suppression, and rapid visual processing. Hidden-object training has been shown to improve visual search speed but not attentional blink, object tracking, or verbal span (*14*), suggesting that transfer is limited to shared cognitive demands (*15*). Non-action games have also been found to improve processing speed, attention, and visuospatial performance in older adults (*16, 17*). Inhibitory control, which is particularly susceptible to age-related decline (*18*), may also benefit from such practice (*19*).

Creative cognition has seldom been examined as an outcome of game-based interventions. A PubMed search of titles and abstracts up to 2025 (fig. S1, A and B) identified 1,738 records on video games and cognition, but only 80 addressed video games and creativity. Among these, 14 employed a training, intervention, or trial design, and 4 combined creativity with EEG. Creative thinking emerges from the interaction of executive, associative, and motivational processes (*20, 21*). Games may promote creative thinking through flow, co-creation, and intrinsic motivation (*22, 23*). Divergent thinking relies on inhibiting dominant associations and flexibly switching between semantic categories (*24*). Attentional regulation supports creative performance (*25*), and frontal dynamics during idea generation are related to affective state and idea originality (*26*). Training gains may also depend on personality traits and beliefs about one’s abilities (*27*), such as openness to experience (*28*) and creative mindsets (*29*). Electroencephalography (EEG) provides a scalable window onto such changes. Beyond oscillatory power, the aperiodic component of the power spectrum and measures of signal complexity index cortical state, cognitive demands, and age (*30–33*).

Most intervention studies focus on a narrow age range or compare young and older adults, without examining whether effects vary continuously with age. In the same PubMed search, only 19 records on video games and cognition addressed the adult lifespan, and only 68 mentioned an active control condition (fig. S1B). Few intervention studies have combined executive, spatial, and creative outcomes within a single preregistered design (*5, 34*). Evaluations of commercial games frequently lack an active control condition to distinguish intervention effects from practice and retest effects (*5, 11*). To address these gaps, we conducted a preregistered controlled study of a commercial hidden-object game with adults aged 18–81 years. On-screen reading served as the active control condition, and the game server logged gameplay. Six computerized tasks assessed cognitive performance, and the Alternate Uses Task (AUT) measured creative cognition with a different, randomly selected object at each session (*35*). A portable headband recorded frontal EEG during all tasks. Two preregistered hypotheses were tested: first, that gaming would enhance performance on tasks measuring working memory (WM), processing speed, spatial cognition, and creative cognition, potentially to varying degrees across ages. Second, gaming would alter frontal activity in a manner associated with enhanced cognitive processing.

Previous EEG studies of video gaming have reported heterogeneous changes across frequency bands, regions, and game genres (*36*), and conventional band power conflates oscillatory and aperiodic activity (*37*). Therefore, the preregistration left EEG parameters and the direction of change unspecified. We characterized frontal activity using aperiodic and complexity measures, and we tested all EEG effects two-sided. The study also examined whether openness and creative mindsets moderated intervention effects. The gaming group improved on most outcomes, but not more than the reading group; gains shared with an active control condition resembled cognitive benefits. In contrast, frontal aperiodic activity and signal complexity changed differently between the two groups, primarily at retest after reading.

## Results

### Participants, adherence, and engagement

Fig. 1 shows the study design (Fig. 1A) and the participant flow (Fig. 1B).

**Fig. 1.**
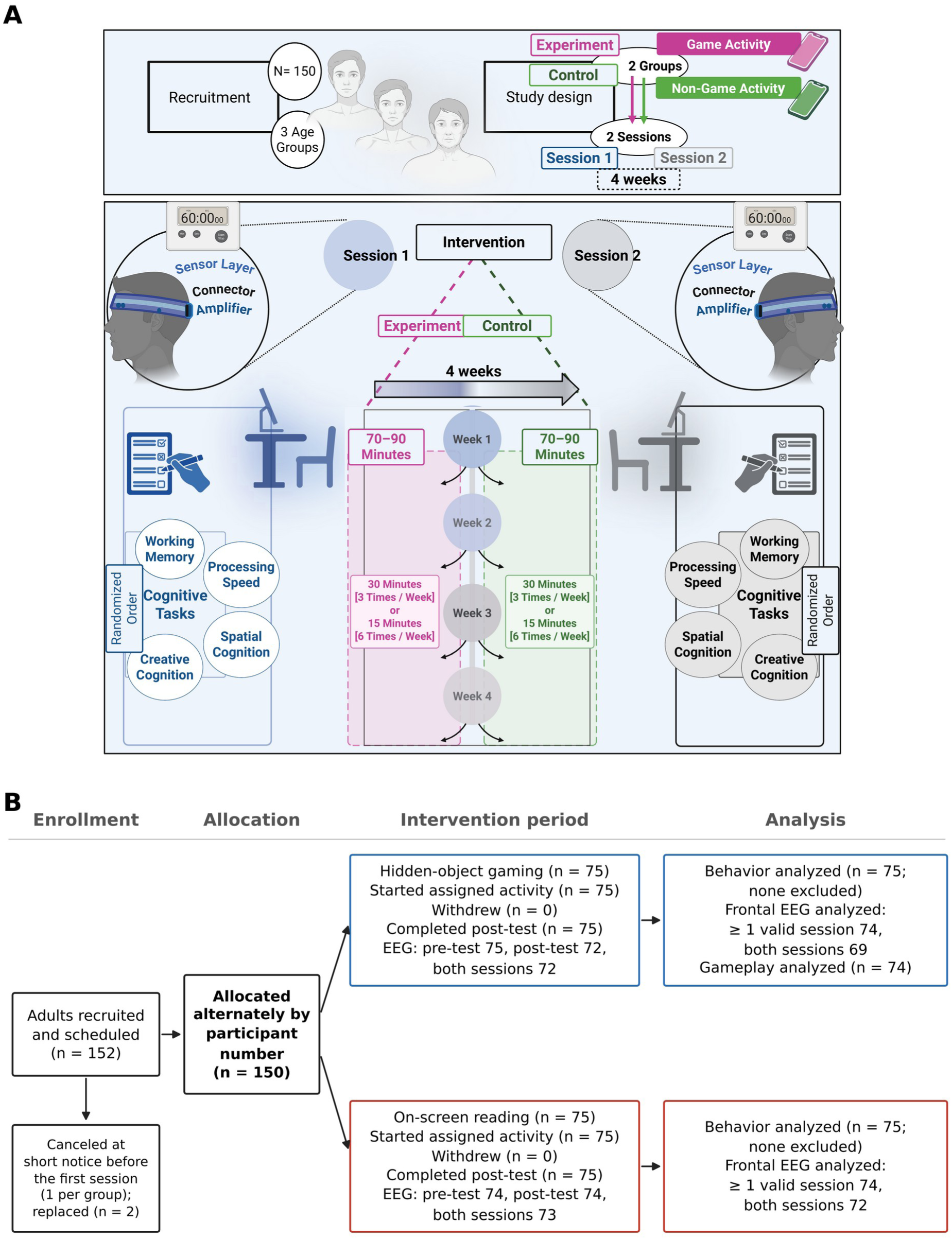
Study design and participant flow. (**A**) Adults from three age groups were alternately allocated, based on enrollment order, to either a gaming (experimental) group or a reading group (active control, non-game screen activity). Both groups attended two laboratory sessions spaced four weeks apart. During each session, participants wore a four-channel electroencephalography (EEG) headband and completed tasks assessing working memory (WM), processing speed, spatial cognition, and creative cognition in randomized order. Between sessions, both groups engaged in their assigned activity for 70–90 minutes per week; the boxed text provides two example schedules (30 minutes three times per week or 15 minutes six times per week). (**B**) Participant flow from enrollment to analysis. Two scheduled participants, one from each group, canceled at short notice before the first session and were replaced; no participant withdrew. EEG counts indicate the number of recordings available per session. The number of individuals who responded to advertisements and were screened prior to scheduling was not recorded.

We allocated 150 adults alternately to the gaming group (*n* = 75) or the reading group (*n* = 75; Fig. 1). The sample comprised 86 female participants, 62 male participants, and two participants who reported another option for sex (age 18–81 years; mean 47.4, standard deviation [SD] 20.1). All participants completed both sessions (median interval 28 days; range 19–49). The groups did not differ in age, education, daily screen time, age-group composition, sex, openness, or creative mindsets (all *P* > 0.23; Table 1).

**Table 1.** Sample characteristics by group.

| **Characteristic** | **Reading (*n* = 75)** | **Gaming (*n* = 75)** | **Group comparison** |
|---|---|---|---|
| Age, years, mean (SD) | 47.6 (19.8) | 47.1 (20.6) | *t*(148) = −0.14, *P* = 0.89 |
| Age group 18–24 / 25–60 / 61–81, *n* | 13 / 33 / 29 | 17 / 25 / 33 | χ<sup>2</sup>(2) = 1.89, *P* = 0.39 |
| Female/male/other, *n* | 41 / 33 / 1 | 45 / 29 / 1 | χ<sup>2</sup>(1) = 0.25, *P* = 0.62 |
| Education (1–9), mean (SD) | 5.83 (1.98) | 5.44 (1.97) | *t*(148) = −1.20, *P* = 0.23 |
| Daily screen time (1–8), mean (SD) | 4.88 (1.39) | 5.16 (1.54) | *t*(148) = 1.17, *P* = 0.25 |
| Openness (1–5), mean (SD) | 3.80 (0.49) | 3.72 (0.54) | *t*(148) = −1.00, *P* = 0.32 |
| Growth mindset (1–5), mean (SD) | 4.05 (0.43) | 4.01 (0.48) | *t*(148) = −0.46, *P* = 0.64 |
| Fixed mindset (1–5), mean (SD) | 2.32 (0.85) | 2.30 (0.86) | *t*(148) = −0.19, *P* = 0.85 |

Education was coded from 1 (no school-leaving certificate) to 9 (doctorate) and daily screen time from 1 (a few minutes) to 8 (more than 10 h). Sex was compared between female and male participants. All tests were two-sided.

Adherence rates were high, and no participant reported problems related to the study activities. The game server logged gameplay; however, reading time could not be objectively tracked, so participants in the reading group self-reported their reading during weekly check-ins. Logged core gameplay averaged 523.2 min in total (SD 245.4; *n* = 74 with available logs), or 122.1 min per week (SD 60.6; median 103.6). In the gaming group, 92% of participants exceeded 70 min per week. Self-reported experience with June’s Journey increased in the gaming group (pre-test mean 1.27, post-test mean 3.43) and, to a lesser extent, in the reading group (1.09 and 1.85). Participants rated gaming as more pleasant than reading (Self-Assessment Manikin [SAM] valence, 6.24 versus 5.73; *t*(148) = 2.20, *P* = 0.029), while arousal ratings did not differ (4.00 versus 4.10; *t*(148) = −0.34, *P* = 0.73). At baseline, the only difference between groups was in 3-back *d′*, which was higher in the gaming group (1.47 versus 1.14; *t*(148) = 2.20, *P* = 0.029). Table 2 presents descriptive statistics for all outcomes, and fig. S2 illustrates the change in each outcome on a common scale.

**Table 2.**
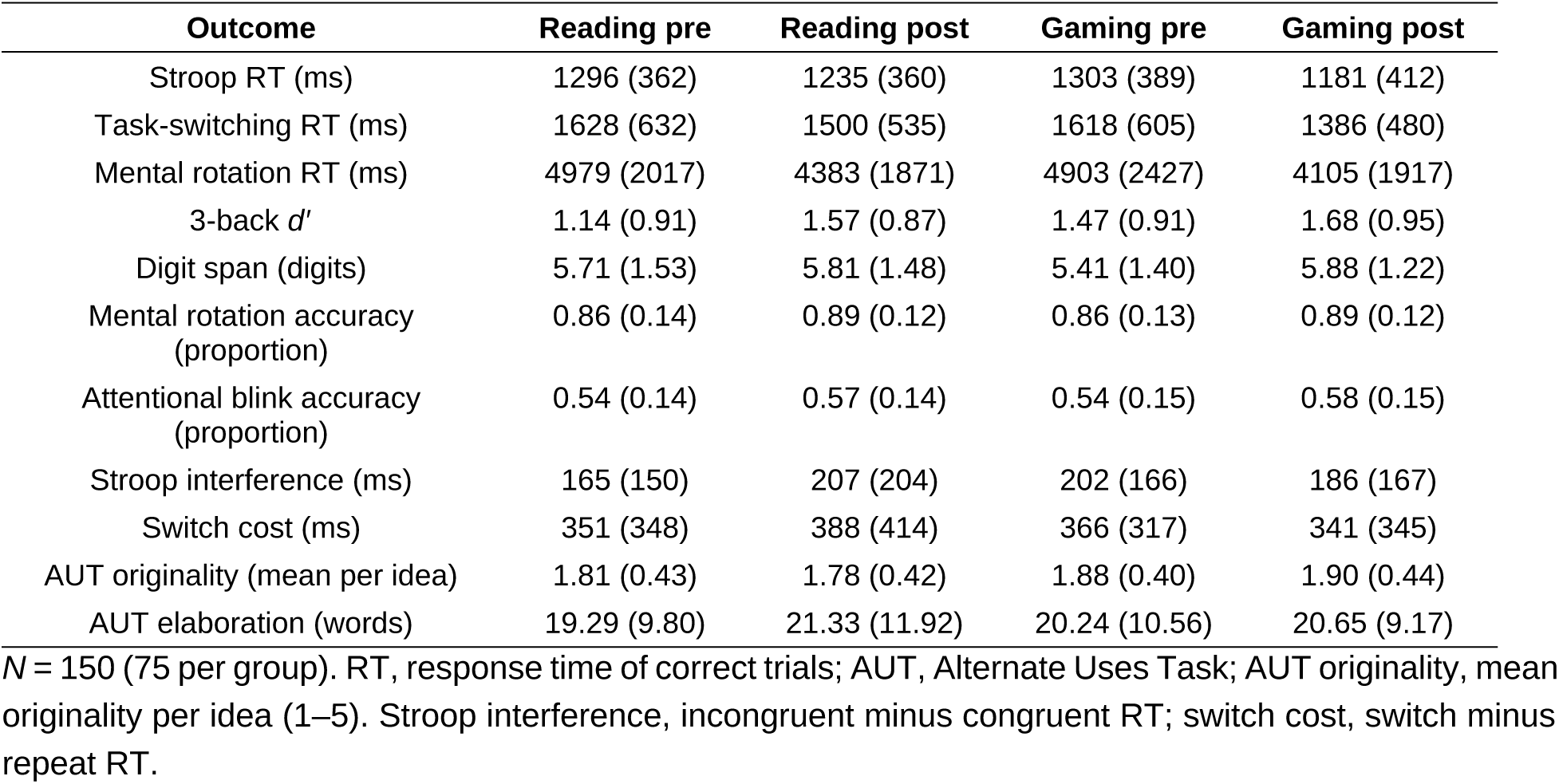
Cognitive and creative outcomes by group and session, mean (SD)

### Gaming and reading resulted in comparable cognitive gains

Fig. 2 shows, for all 11 outcomes, the number of significant improvements (Fig. 2A), the changes within each group (Fig. 2B), and the difference in change between the groups (Fig. 2C).

**Fig. 2.**
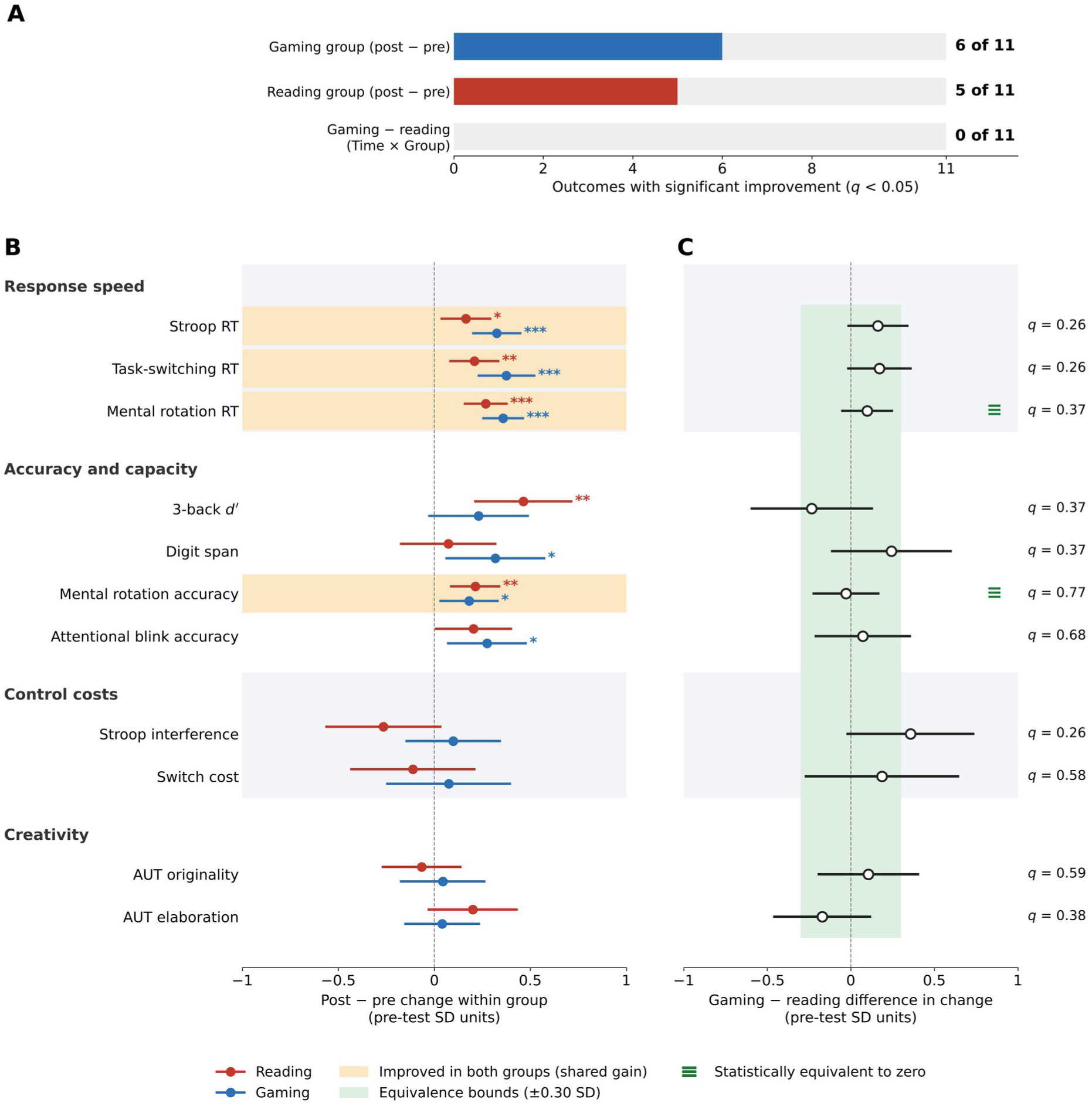
Gaming and reading yielded comparable cognitive gains. (**A**) Number of outcomes (of 11) that improved significantly from pre-test to post-test within the gaming group, within the reading group, and in the gaming − reading comparison (Time × Group; *q* < 0.05). A single-group evaluation of the game would have counted six significant improvements; no outcome improved more after gaming than after reading. (**B**) Mean standardized change (post − pre, pre-test SD units; 95% confidence intervals) in the reading ( *n* = 75) and gaming (*n* = 75) groups. Response times and control costs are sign-reversed so that positive values indicate improvement. Asterisks mark significant within-group change (paired *t*-tests, false-discovery-rate-corrected across 22 tests; \**q* < 0.05, \*\**q* < 0.01, \*\*\**q* < 0.001). Amber shading marks outcomes that improved significantly in both groups. (**C**) Difference in change between groups (gaming − reading; Time × Group interaction from linear mixed-effects models; 95% confidence intervals); positive values indicate greater improvement in the gaming group. *q*, false-discovery-rate-adjusted *P* value across the 11 outcomes. The green band marks the equivalence bounds of ±0.30 pre-test SD, and ≡ marks effects that were statistically equivalent to zero (two one-sided tests, *P* < 0.05). Outcomes are grouped into response speed, accuracy and capacity, control costs, and creativity (bold headings, alternating grey bands). AUT, Alternate Uses Task; RT, response time; SD, standard deviation.

Within-group analyses showed significant improvement in the gaming group on six of the eleven outcomes: Stroop response time (RT), task-switching RT, mental rotation RT, mental rotation accuracy, digit span, and attentional blink accuracy (Fig. 2A). An uncontrolled evaluation could interpret this pattern as a broad cognitive benefit. However, the reading group also improved on five outcomes, and none of the gains after gaming exceeded those after reading (Fig. 2, B and C).

Both groups demonstrated improvement on most outcomes (Fig. 2B). We refer to these shared gains, attributed to repeated testing and other factors common to both activities, as practice effects (*5, 11*). The absence of a passive control group precludes separation of these sources. Both groups exhibited faster performance on all three RT measures and greater accuracy in mental rotation (all *q* ≤ 0.039; amber shading). The gaming group also improved in digit span (*q* = 0.036) and attentional blink accuracy (*q* = 0.027), while the reading group improved in 3-back *d′* (*q* = 0.002). None of these changes differed significantly between groups (Fig. 2C). Point estimates favored the gaming group for Stroop interference (*b* = −0.36, 95% confidence interval [CI] −0.73 to 0.02, *P* = 0.063), Stroop RT (*b* = −0.16, 95% CI −0.34 to 0.01, *P* = 0.071), and task-switching RT (*b* = −0.17, 95% CI −0.36 to 0.02, *P* = 0.072). All three confidence intervals included zero. The remaining outcomes showed no differential change (all *P* ≥ 0.17). Table 3 presents the preregistered Time × Group estimates for all 11 outcomes.

**Table 3.** Linear mixed-effects estimates of the intervention effect and its moderation by age.

| **Domain** | **Outcome** | ***b* Time × Group** | **95% CI** | ***P*** | ***q*** | ***b* × Age** | ***P*** | ***P* equiv.** |
|---|---|---|---|---|---|---|---|---|
| Response speed | Stroop RT | −0.16 | [−0.34, 0.01] | 0.071 | 0.264 | 0.03 | 0.542 | 0.062 |
| Response speed | Task-switching RT | −0.17 | [−0.36, 0.02] | 0.072 | 0.264 | 0.01 | 0.775 | 0.089 |
| Response speed | Mental rotation RT | −0.10 | [−0.25, 0.05] | 0.197 | 0.372 | −0.05 | 0.173 | 0.004 |
| Accuracy and capacity | 3-back *d*′ | −0.23 | [−0.59, 0.13] | 0.203 | 0.372 | 0.07 | 0.465 | 0.359 |
| Accuracy and capacity | Digit span | 0.24 | [−0.11, 0.60] | 0.179 | 0.372 | 0.03 | 0.753 | 0.376 |
| Accuracy and capacity | Mental rotation accuracy | −0.03 | [−0.22, 0.16] | 0.774 | 0.774 | 0.02 | 0.649 | 0.003 |
| Accuracy and capacity | Attentional blink accuracy | 0.07 | [−0.21, 0.35] | 0.616 | 0.677 | 0.07 | 0.306 | 0.056 |
| Control costs | Stroop interference | −0.36 | [−0.73, 0.02] | 0.063 | 0.264 | −0.21 | 0.028 | 0.617 |
| Control costs | Switch cost | −0.19 | [−0.64, 0.27] | 0.422 | 0.580 | 0.02 | 0.897 | 0.313 |
| Creativity | AUT originality (mean per idea) | 0.11 | [−0.19, 0.40] | 0.486 | 0.594 | 0.02 | 0.838 | 0.099 |
| Creativity | AUT elaboration | −0.17 | [−0.46, 0.12] | 0.242 | 0.380 | −0.01 | 0.891 | 0.189 |

*N* = 150. AUT originality is the mean originality per idea. Estimates are expressed in pre-test SD units; negative values for RT, interference, and switch cost indicate a greater improvement in the gaming group. × Age, Time × Group × Age interaction per decade; *q*, false-discovery-rate-adjusted *P* value across the 11 outcomes. Models included sex and education as covariates and a random intercept for participants; all tests were two-sided. *P* equiv., equivalence test (two one-sided tests) with equivalence bounds of ±0.30 pre-test SD. Outcomes are grouped as in Fig. 2.

No Time × Group interaction remained significant after correction for multiple comparisons (all *q* ≥ 0.26). The preregistered multivariate test showed no overall intervention effect (Wilks’ Λ = 0.913, *F*(11, 136) = 1.18, *P* = 0.306) and no Group × Age interaction (Λ = 0.933, *F*(11, 136) = 0.88, *P* = 0.558). These findings do not support the cognitive hypothesis. Equivalence tests (*38*) used bounds of ±0.30 pre-test SD, consistent with pooled effect sizes from meta-analyses of game-based and computerized cognitive training (*6, 10*). Effects on mental rotation accuracy and RT were statistically equivalent to zero (both *P* ≤ 0.004; Table 3). For the remaining outcomes, the 90% confidence intervals included effects of 0.30 SD, suggesting that small effects cannot be excluded. The narrowest equivalence bounds supported by the data ranged from 0.19 SD (mental rotation accuracy) to 0.67 SD (Stroop interference); effects larger than 0.57 SD were excluded for all outcomes except Stroop interference.

Divergent thinking exhibited a similar pattern, with improvements reflecting the number of ideas generated rather than their originality. Because summed originality depends on fluency (*39*), we used mean originality per idea as the primary measure of originality. The preregistered summed score was decomposed into fluency (number of ideas), mean originality, and words per idea (Materials and Methods; fig. S2). Mean originality did not change in either group (reading, *d* = −0.07, *q* = 0.63; gaming, *d* = 0.05, *q* = 0.69) and did not differ between groups (Time × Group, *b* = 0.11, 95% CI −0.19 to 0.40, *P* = 0.49). Fluency increased in both groups (reading, *d* = 0.30, *q* = 0.036; gaming, *d* = 0.50, *q* < 0.001), with no significant Time × Group interaction (*b* = 0.11, 95% CI −0.16 to 0.39, *P* = 0.42). Words per idea decreased following gaming (*d* = −0.25, *P* = 0.032, *q* = 0.064) but not after reading (*d* = −0.10, *P* = 0.39), and the Time × Group difference was not significant (*b* = −0.08, 95% CI −0.40 to 0.24, *P* = 0.62). The change in summed originality was strongly correlated with the change in fluency (ρ = 0.84, *P* < 0.001), indicating that the summed score is best interpreted as a fluency-weighted composite. In the reading group, test–retest reliability was *r* = 0.72 for fluency and *r* = 0.62 for mean originality.

The absence of group differences was consistent across alternative analyses (fig. S3A). As a sensitivity analysis, an analysis of covariance (ANCOVA) of post-test scores adjusted for pre-test scores (Materials and Methods) indicated faster task switching after gaming (*d* = −0.17, *P* = 0.033), with no other significant group differences (all *P* ≥ 0.071). Excluding age interactions or including enrollment order changed no estimate by more than 0.006 SD, and enrollment order did not moderate any group effect (all *P* ≥ 0.15; Supplementary Text, section S3). Within the preregistered age ranges (18–26 and 60–80 years, *n* = 119), only Stroop interference showed nominal differences between groups (fig. S3A). In the reading group, test–retest reliability was high for RT and accuracy measures (*r* = 0.74 to 0.85). It was low for difference scores and WM indices (switch cost, *r* = 0.25; Stroop interference, *r* = 0.34; 3-back *d′*, *r* = 0.35; digit span, *r* = 0.44), which limits their sensitivity to change (fig. S3B) (*40*).

### An age-dependent pattern in inhibitory control

Among the Time × Group × Age interactions, only the Stroop interference interaction was statistically significant (*b* = −0.21 per decade, standard error [SE] 0.10, *P* = 0.028). This result was not significant after correction for multiple outcomes (*q* = 0.31; Table 3). No other outcomes demonstrated an age-dependent intervention effect (all *P* ≥ 0.17). Age dependence was a preregistered analysis, and we observed a similar pattern within the preregistered age ranges (*b* = −0.48, *P* = 0.029; Time × Group × Age group, *P* = 0.042). Fig. 3 shows this pattern, which is considered hypothesis-generating (Fig. 3, A and B), along with the within-group changes in each age group (Fig. 3C).

**Fig. 3.**
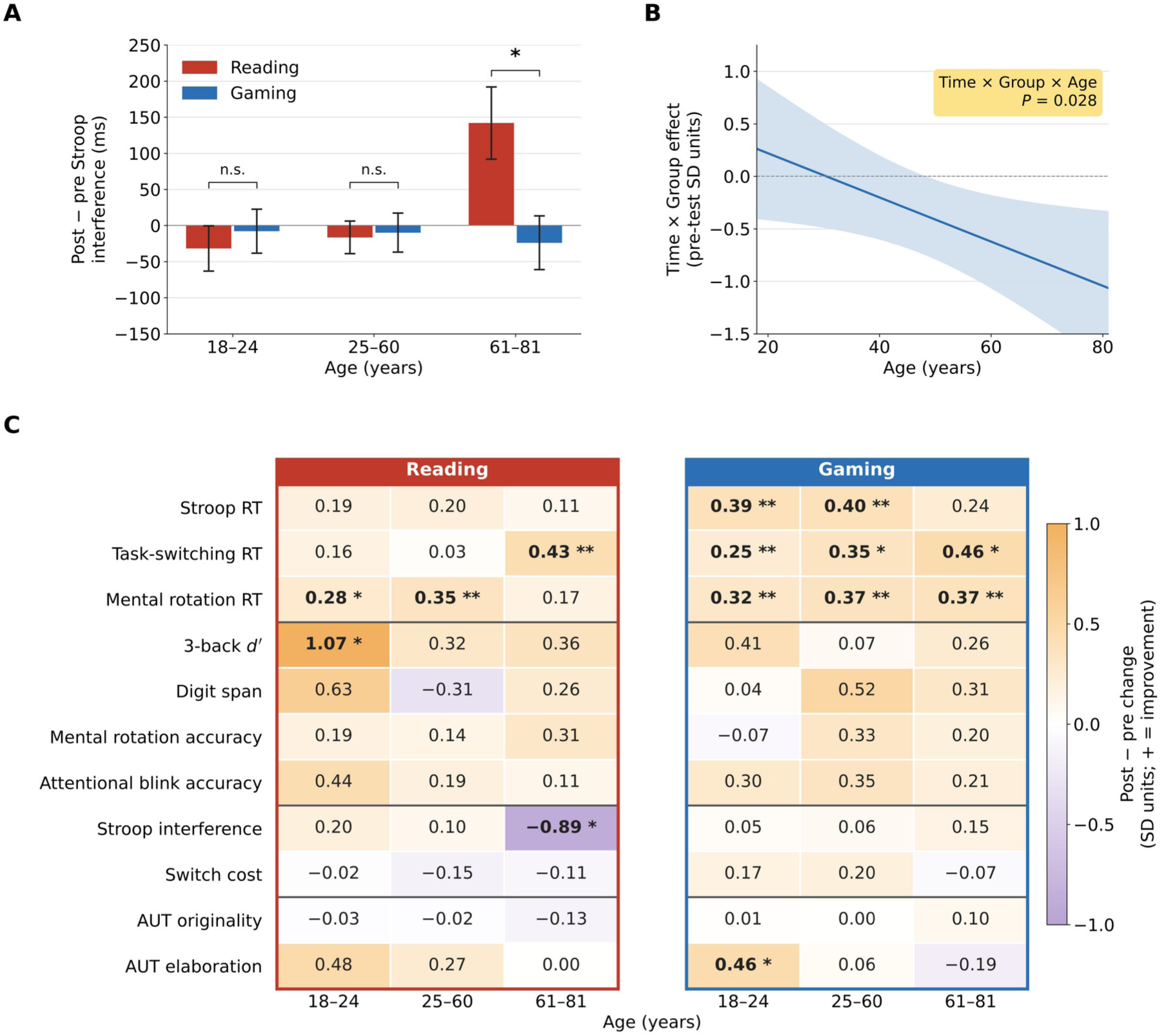
Age-dependent pattern in inhibitory control and within-group change across all outcomes. (**A**) Mean change in Stroop interference (post − pre, ms) in the reading and gaming groups for young adults (18–24 years, *n* = 30), adults (25–60 years, *n* = 58), and older adults (61–81 years, *n* = 62). Positive values indicate increased interference, reflecting poorer inhibitory control. Error bars represent ±1 standard error of the mean. Brackets indicate analyses of covariance within each age group (\**P* < 0.05; n.s., not significant). (**B**) Model-implied Time × Group effect on Stroop interference (pre-test SD units) as a function of age, derived from the linear mixed-effects model (*n* = 150). Negative values indicate a smaller increase in interference in the gaming group compared to the reading group. The band represents the 95% confidence interval. The highlighted *P* value refers to the Time × Group × Age interaction, which was not significant after correction across the 11 outcomes (*q* = 0.31). (**C**) Mean post − pre change for all 11 outcomes, standardized to the full-sample pre-test SD, in each group and age group, grouped into response speed, accuracy and capacity, control costs, and creativity (dark horizontal lines). Positive values indicate improvement; RTs and control costs are sign-reversed. Orange cells indicate improvement, and purple cells indicate decline. Significant values are printed in bold and marked with asterisks (\**q* < 0.05, \*\**q* < 0.01; paired *t*-tests, false-discovery-rate-corrected across 66 tests). Reading, *n* = 13, 33, and 29; gaming, *n* = 17, 25, and 33 (18–24, 25–60, and 61–81 years). AUT, Alternate Uses Task; RT, response time; SD, standard deviation.

The age dependence reflected increased interference among older readers rather than improvement among older gamers (Fig. 3, A and B). Stroop interference remained stable in young adults and adults in both groups (Fig. 3A). Among older readers, interference increased (+141.9 ms, SD 269.4), whereas it did not increase in older gamers (−24.0 ms, SD 213.4). At pre-test, older gamers exhibited numerically higher interference than older readers (260.5 versus 162.0 ms; *t*(60) = 1.90, *P* = 0.063). After adjusting for pre-test interference, post-test interference was lower in older gamers (*b* = −119.2 ms, *d* = −0.57, *P* = 0.046; fig. S4B). The model-implied intervention effect was negligible at 21 years (*b* = 0.20, *P* = 0.53), approached significance at the mean age of 47 years (*b* = −0.35, *P* = 0.069), and reached significance at 70 years (*b* = −0.83, SE 0.29, *P* = 0.004; Fig. 3B). Within groups (Fig. 3C), a significant increase in Stroop interference was observed only among older readers (*q* = 0.043). Task switching improved among gamers in all three age groups (all *q* ≤ 0.020) and among older readers. Significant RT gains occurred in eight of the nine age-group cells in the gaming group but in only three of the nine cells in the reading group. Significant gains in 3-back *d′* were limited to young readers (*q* = 0.025), and gains in AUT elaboration were limited to young gamers (*q* = 0.045). Mean originality did not change in any age group.

Female participants showed slower and less accurate performance in mental rotation than male participants (both *q* ≤ 0.006). Sex did not moderate any intervention effect (all *q* ≥ 0.94). The age-dependent effect on Stroop interference persisted when both age and sex were included in the model (*b* = −0.21 per decade, *P* = 0.032; fig. S4, A and C).

### Personality and creative mindsets moderated few effects

Among the preregistered moderators, only openness significantly moderated the intervention effect after correction. Gaming increased digit span in participants with low openness (−1 SD; *b* = 0.76, *P* = 0.002), but not in those with mean or high openness (Time × Group × Openness, *b* = −0.53, *P* = 0.003, *q* = 0.033; fig. S5, A and C). Fixed mindset nominally moderated the effects on digit span (*b* = 0.43, *P* = 0.016) and originality (*b* = −0.38, *P* = 0.012), while openness moderated the effect on elaboration (*b* = −0.32, *P* = 0.030). None of these effects remained significant after correction (all *q* ≥ 0.086). Growth mindset is reported separately (fig. S5, B and C) because of the low internal consistency of the translated subscale (α = 0.41). At baseline, mean originality was positively correlated with openness (ρ = 0.18, *P* = 0.028) and negatively correlated with fixed mindset (ρ = −0.17, *P* = 0.035). We examined individual differences beyond these traits in three further analyses: ten additional moderators, baseline-dependent effects (compensation or magnification) (*41*), and reliable individual change. None of these analyses showed effects beyond chance (5 of 130 moderation tests with *P* < 0.05, all *q* ≥ 0.44; Supplementary Text, section S6).

### Gameplay and signal detection

Fig. 4 shows engagement with the game (Fig. 4A) and the change in 3-back performance in each group (Fig. 4, B and C).

**Fig. 4.**
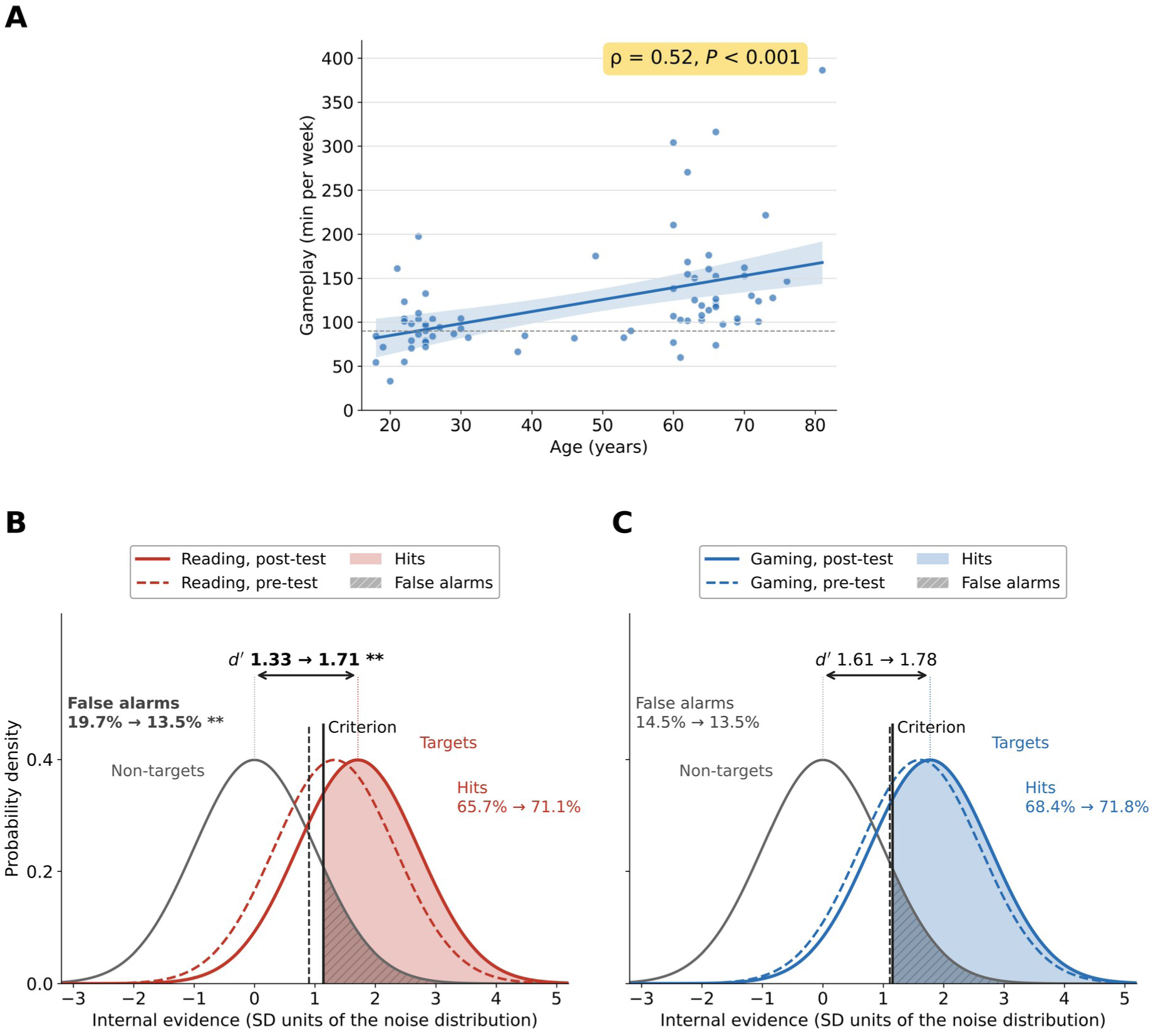
Gameplay and signal detection in the 3-back task. (**A**) Logged gameplay per week is presented as a function of age in the gaming group (*n* = 74). The dashed line marks the upper bound of the instructed 70–90 minutes per week, while the solid line and shaded band represent the least-squares fit and its 95% confidence interval. The highlighted value denotes the Spearman correlation (ρ). (**B** and **C**) The signal detection model illustrates 3-back performance in the reading (**B**) and gaming (**C**) groups (*n* = 75 per group; legend boxes above each panel). Grey curves depict the distribution of internal evidence for non-targets, and colored curves depict that for targets. The horizontal arrow represents sensitivity (*d′*), defined as the distance between the two distributions. Vertical lines indicate the decision criterion (dashed for pre-test; solid for post-test). Responses beyond the criterion are classified as hits (colored area) or false alarms (hatched grey area). Labels indicate the observed pre-test and post-test means. Asterisks denote significant within-group change (\*\**q* < 0.01; paired t-tests, false-discovery-rate-corrected across ten tests). No Time × Group interaction remained significant after correction (all *q* ≥ 0.06). This analysis was not specified in the preregistration.

Older participants played more than younger participants (ρ = 0.52, *P* < 0.001; Fig. 4A). Participants who reported higher enjoyment of the game also played more (ρ = 0.31, *P* = 0.007). Younger participants engaged more often in the optional decoration activity (ρ = −0.23, *P* = 0.047). Within the gaming group, gameplay, enjoyment, arousal, and in-game creative behavior (decoration movements, in-game resources, and expert-rated creative decorations) did not predict changes in speed, capacity, originality, or Stroop interference (all |ρ| ≤ 0.20, all *P* ≥ 0.08; fig. S6B). To determine whether gaming influenced speed rather than capacity, we averaged RT measures into a speed composite and accuracy or capacity measures into a capacity composite (Materials and Methods). The speed composite showed a larger numerical improvement after gaming than after reading, but the Time × Group difference was not significant (*b* = 0.15, 95% CI −0.01 to 0.31, *P* = 0.075). The capacity composite improved to a similar extent in both groups (*b* = 0.04, 95% CI −0.20 to 0.27, *P* = 0.763; fig. S6A). A composite of tasks selected from preliminary EEG analyses is also presented in fig. S6A. Because the final EEG analyses did not support this selection, it is not interpreted further.

WM improvement after reading was driven by fewer false alarms rather than more hits (Fig. 4B). Signal detection analysis of the 3-back task distinguished sensitivity from response bias (*42*). Following the reading intervention, the false-alarm rate declined from 19.7% to 13.5% (*d* = −0.45, *q* = 0.003), accompanied by a corresponding increase in sensitivity. Neither the hit rate nor the criterion changed significantly (*q* ≥ 0.10). In contrast, after gaming, neither the false-alarm rate (14.5% to 13.5%) nor the hit rate (68.4% to 71.8%) changed (Fig. 4C). No Time × Group interaction for hit rate, false-alarm rate, sensitivity, or criterion remained significant after correction (all *q* ≥ 0.06). At baseline, the reading group exhibited a higher false-alarm rate (19.7% versus 14.5%), which accounted for the only baseline group difference (3-back *d′*; Table 2). This pattern is consistent with regression toward the mean.

### Frontal EEG activity changed differently in the two groups

A total of 295 EEG recordings from 150 participants were analyzed, with 145 contributing recordings at both sessions (Materials and Methods). Artifact rejection procedures excluded epochs affected by signal loss, muscle activity, poor electrode contact, movement, and, at frontal electrodes, eye blinks. After rejection, 77% of 2-s epochs were retained at frontal electrodes and 55% at temporoparietal electrodes; windows with fewer than 15 clean epochs were excluded (Materials and Methods). Retention, muscle activity, blink rate, and signal loss did not differ between groups (all *P* ≥ 0.10). The line-noise ratio, an index of electrode contact, increased post-test in the reading group (*P* = 0.021). The aperiodic model fit the spectra closely (median R² = 0.97). Depending on the measure and validity criteria, analyses of change included 141 to 148 participants (Materials and Methods). No between-group differences were observed in any frontal measure at baseline (all |d| ≤ 0.05, all *P* ≥ 0.77).

Frontal activity, for which the preregistration specified no EEG parameters, changed differently in the two groups. When averaged across all task windows, the Time × Group interaction was significant for the aperiodic exponent (*b* = 0.41, 95% CI 0.07 to 0.75, *P* = 0.017), the aperiodic offset (*b* = 0.57, 95% CI 0.15 to 0.99, *P* = 0.008), and the Higuchi fractal dimension (*b* = −0.37, 95% CI −0.70 to −0.05, *P* = 0.026; all three *q* ≤ 0.034). It was not significant for relative theta power (*b* = 0.01, 95% CI −0.38 to 0.40, *P* = 0.961). ANCOVA of post-test values, adjusted for pre-test values, confirmed these effects (exponent, *d* = 0.45, *P* = 0.003; offset, *d* = 0.58, *P* = 0.001; fractal dimension, *d* = −0.40, *P* = 0.008). Lempel–Ziv complexity, a secondary measure, changed in the same direction as the fractal dimension (*b* = −0.45, *P* = 0.014). Neither age (all *q* ≥ 0.73) nor sex (all *q* ≥ 0.21) moderated these effects, including within single task windows (sex, all *q* ≥ 0.24).

No significant Time × Group effect was observed at temporoparietal electrodes (all *q* ≥ 0.99). The direction and magnitude of the effects were consistent across ten cleaning and analysis specifications (Materials and Methods) (exponent, *b* = 0.33 to 0.60; offset, *b* = 0.41 to 0.68; fractal dimension, *b* = −0.26 to −0.51; fig. S7, A to C). A permutation test of group labels confirmed the primary estimates (exponent, *P* = 0.024; offset, *P* = 0.010; fractal dimension, *P* = 0.023), and no single task window accounted for the effects (leaving out one window at a time, all *P* ≤ 0.032). The differential increase in the line-noise ratio did not account for the observed effects. Within the reading group, changes in the line-noise ratio were unrelated to changes in the exponent, offset, or fractal dimension (all |ρ| ≤ 0.07, all *P* ≥ 0.58). Adjusting for this ratio left the group differences in the exponent (*P* = 0.032) and offset (*P* = 0.017) significant (fractal dimension, *P* = 0.055; Supplementary Text, section S4). At baseline, frontal aperiodic parameters and relative theta power during task performance were not associated with age (exponent, ρ = 0.01, *P* = 0.902; relative theta, ρ = 0.12, *P* = 0.145). Fig. 5 shows these effects in the power spectra, in individual participants, across task windows, and across analysis specifications.

**Fig. 5.**
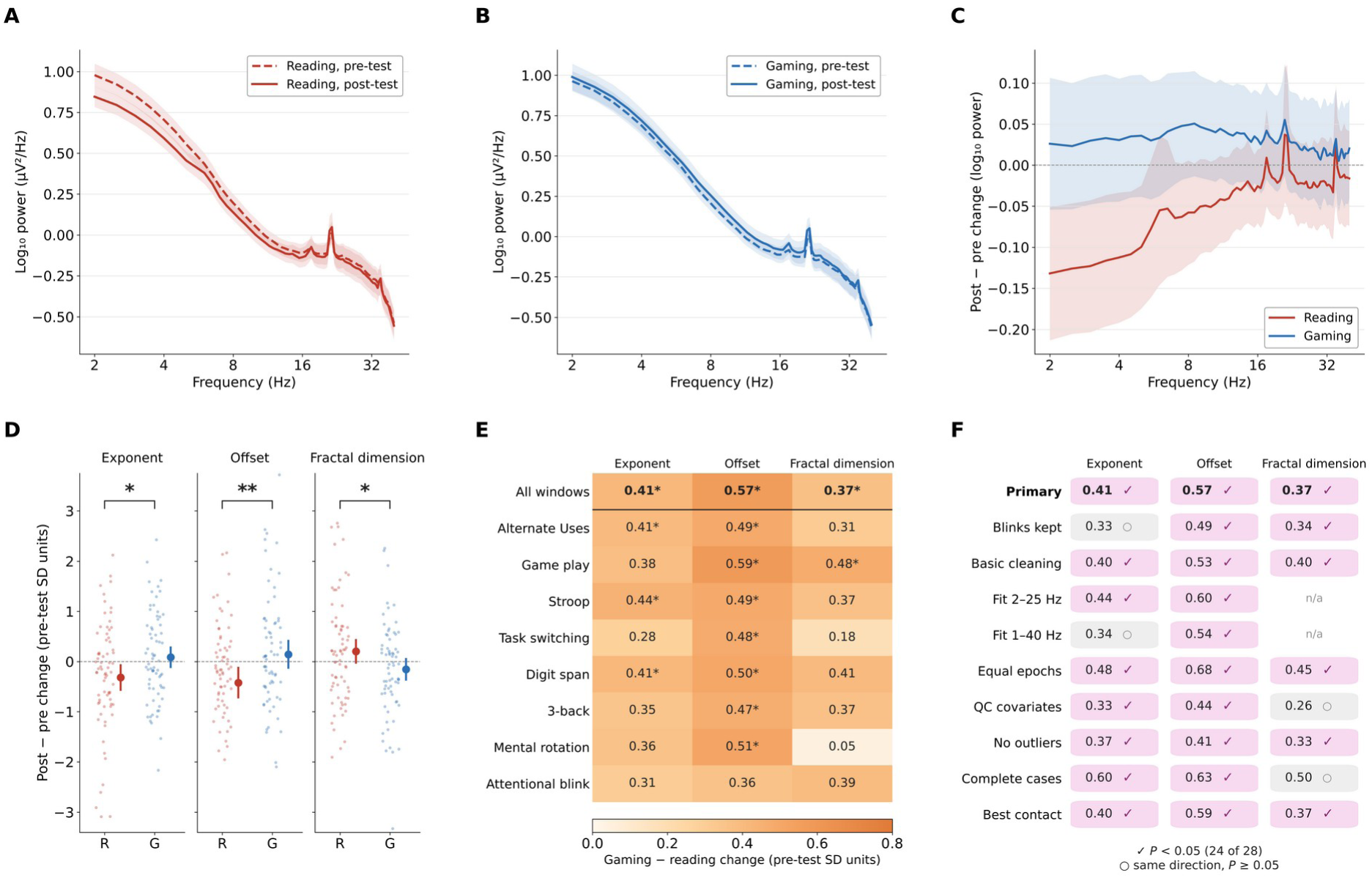
Frontal aperiodic activity and signal complexity changed differently after reading and after gaming. (**A** and **B**) Frontal (AF7, AF8) power spectra at pre-test (dashed) and post-test (solid) in the reading (A; *n* = 73) and gaming (B; *n* = 71) groups, averaged across task windows for participants with recordings at both sessions (shading, 95% confidence intervals). The narrow peak at 21–21.5 Hz is about 1 Hz wide, much narrower than typical brain rhythms, and is therefore most likely of technical origin (device or environmental interference); it did not differ between groups (Supplementary Text, section S4). (**C**) Change in the power spectrum (post − pre; 95% confidence intervals) in both groups. After reading, power decreased mainly at low frequencies, flattening the spectrum; after gaming, the spectrum was nearly unchanged. (**D**) Individual pre–post change (pre-test SD units) in the aperiodic exponent, aperiodic offset, and Higuchi fractal dimension in the reading (R; *n* = 72) and gaming (G; *n* = 69) groups; large symbols show means with 95% confidence intervals. Asterisks on the brackets between R and G mark the preregistered Time × Group interaction (linear mixed-effects models, *n* = 148; \**P* < 0.05, \*\**P* < 0.01; all *q* ≤ 0.034). (**E**) Consistency across task windows: Time × Group estimates (gaming − reading change, pre-test SD units) averaged across all task windows (top row) and within each window; darker orange indicates a larger difference (color scale and cell values). The sign of the fractal dimension is reversed, so positive values indicate lower complexity after gaming than after reading. Asterisks mark estimates with *P* < 0.05; no window-specific estimate survived correction across 32 tests (all *q* ≥ 0.13). (**F**) Robustness across analyses: Time × Group estimates for the primary analysis and nine alternative cleaning and analysis specifications (Materials and Methods; fig. S7). Row labels: Primary, full cleaning with blink epochs removed; Blinks kept, blink epochs retained; Basic cleaning, amplitude- and variance-based cleaning only; Fit 2–25 Hz and Fit 1–40 Hz, alternative aperiodic fit ranges; Equal epochs, first 15 clean epochs per window; QC covariates, adjusted for data-quality measures; No outliers, change-score outliers (>3 SD) excluded; Complete cases, valid data in all windows at both sessions; Best contact, 10% of sessions with the highest line-noise ratio excluded. Light magenta cells with a check mark, *P* < 0.05 (24 of 28 estimates); grey cells with an open circle, same direction with *P* ≥ 0.05; n/a, spectral fit ranges do not apply to the fractal dimension. All 28 estimates had the same sign as the primary analysis. All panels are based on the fully cleaned data.

The group difference arose mainly from changes in the reading group (Fig. 5, A to D). After reading, power decreased most at low frequencies, flattening the spectrum, whereas the spectrum after gaming remained nearly unchanged (Fig. 5, A to C). In the reading group, the exponent flattened (*d* = −0.32, *P* = 0.022) and the offset decreased (*d* = −0.42, *P* = 0.010). Neither within-group change remained significant after false-discovery-rate correction (*q* ≥ 0.083; Fig. 5D). The fractal dimension shifted in opposite directions in the two groups (reading, *d* = 0.20; gaming, *d* = −0.16; both *q* ≥ 0.29), and the gaming group exhibited no significant change in any measure (all | d| ≤ 0.16, all *q* ≥ 0.36). The interaction tests the difference between the two changes, not each change against zero; it can therefore be significant even when neither within-group change is. Compared with reading, the exponent was steeper, the offset higher, and the fractal dimension lower after gaming across all eight task windows (Fig. 5E).

The largest window-specific estimates were observed for the exponent during the Stroop task (*b* = 0.44, *P* = 0.040) and for the fractal dimension during gameplay (*b* = −0.48, *P* = 0.021). None remained significant after correction for 32 tests (all *q* ≥ 0.13). Across the ten cleaning and analysis specifications (Fig. 5F), all three estimates maintained the same sign and similar magnitude. Frontal multiscale entropy increased at retest at coarse timescales (23.4–39.1 ms) in both groups (reading, *d* = 0.47, *P* = 0.002; gaming, *d* = 0.33, *P* = 0.013; Time × Group, *P* = 0.558; fig. S8A). At fine timescales (3.9–11.7 ms), entropy increased after reading (*d* = 0.53, *P* < 0.001) but not after gaming (*d* = 0.10, *P* = 0.364; Time × Group, *b* = −0.42, 95% CI −0.75 to −0.10, *P* = 0.011, *q* = 0.046), mirroring the effect on the fractal dimension. Across all frontal measures, the group difference was specific to the aperiodic component and to fine-scale signal complexity (fig. S8B). In the reading group, the change at retest was most pronounced during idea generation in the AUT (exponent, *d* = −0.71; offset, *d* = −0.79; fractal dimension, *d* = 0.56; all *q* ≤ 0.001; fig. S8C), whereas no window showed a significant change in the gaming group.

Oscillatory and connectivity measures did not differ significantly between groups (fig. S8B). Peak alpha frequency, which slows with age and is associated with processing speed (*43*), decreased with age at baseline (temporoparietal, ρ = −0.19, *P* = 0.039). It showed no significant Time × Group effect (temporoparietal, *b* = −0.01, *P* = 0.977; frontal, *b* = 0.38, *P* = 0.139). Oscillatory theta, alpha, and beta power, separated from the aperiodic component (*37*), as well as task reactivity, an index of neural efficiency (*44*), also showed no significant Time × Group effect (all *q* ≥ 0.28). Moderation by sex for these measures is detailed in Supplementary Text, section S4. Connectivity, quantified using the weighted phase-lag index to minimize the influence of volume conduction (*45*), did not differ between groups for any electrode pair or frequency band (all *q* ≥ 0.54). Changes in frontal EEG were not associated with changes in the corresponding behavioral scores in either group after correction (all *q* ≥ 0.73; fig. S8D).

## Discussion

This preregistered study compared a commercial hidden-object game with an active reading control across the adult lifespan. Fig. 6 summarizes the findings.

**Fig. 6.**
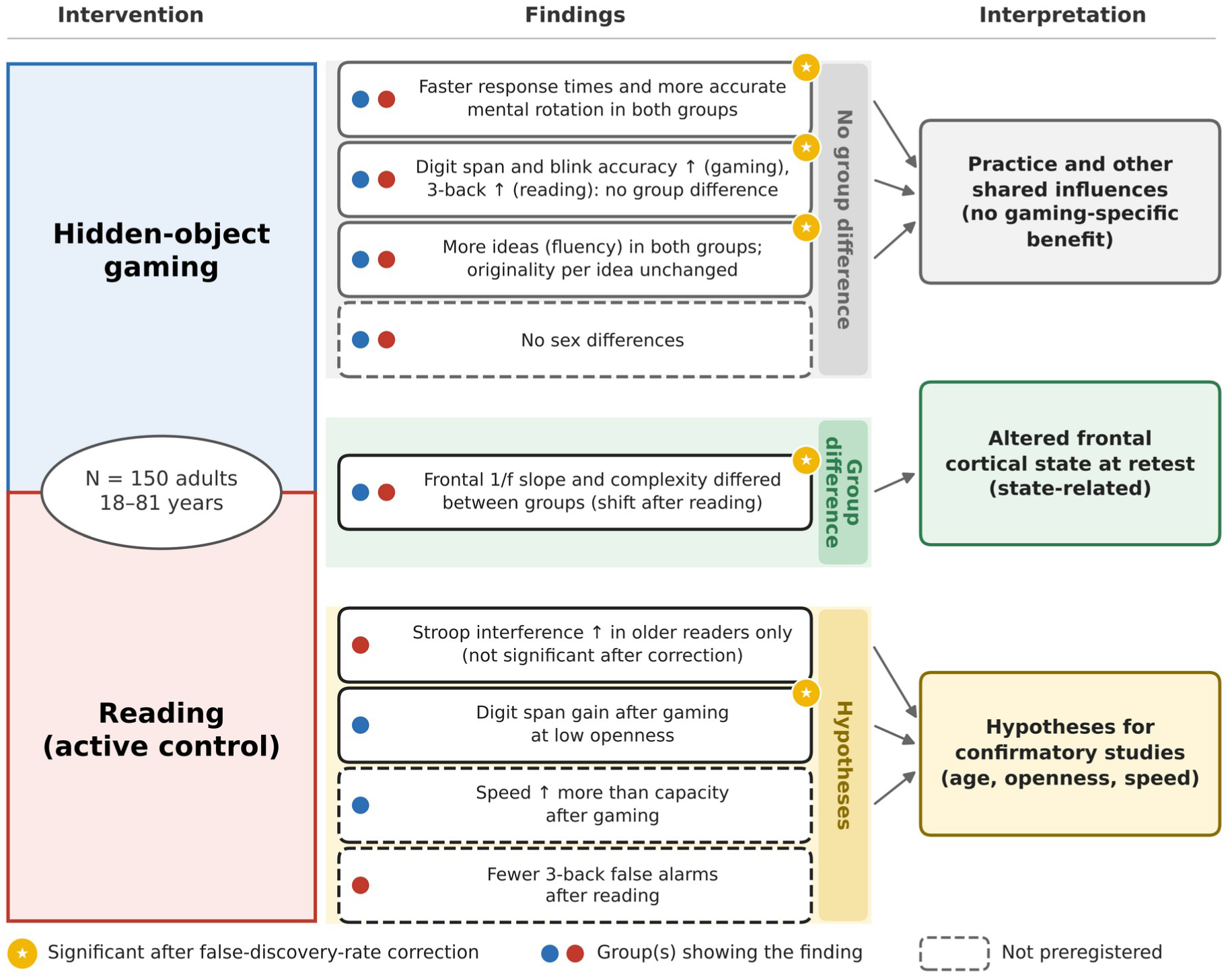
Summary of findings. Left, the two interventions (*N* = 150 adults aged 18–81 years). Middle, principal findings grouped into changes without a group difference (grey), a group difference (green), and hypothesis-generating patterns (yellow). Blue and red dots mark the group or groups showing each finding, and gold stars mark findings that were significant after false-discovery-rate correction. Solid outlines denote preregistered analyses; dashed outlines denote analyses that were not preregistered. ↑, increase; 1/f slope, aperiodic exponent. The larger gain in speed than in capacity after gaming was not significant relative to reading. The decrease in 3-back false alarms after reading is consistent with regression toward the mean from a higher baseline (Supplementary Text, section S5). Right, proposed interpretations; grey arrows link them to the supporting findings.

The gaming group improved on six of eleven outcomes when analyzed on its own, but none of these gains exceeded those in the reading group (Fig. 6). After correction, no outcome differed significantly between groups, and equivalence tests excluded moderate effects for most outcomes (Fig. 2 and Table 3). Gains observed in both groups resembled cognitive benefits, consistent with meta-analytic evidence indicating limited far transfer from video-game training (*5, 12*). This conclusion is supported by a lifespan sample with age modeled continuously, server-logged dose, an active control matched for screen exposure, preregistration, and 295 in-task EEG recordings analyzed under ten specifications.

One group difference was robust: frontal cortical state changed differently in the two groups, and this difference held across ten cleaning and analysis specifications, a permutation test, and the omission of any single task window. An age-dependent pattern in inhibitory control did not survive correction and is treated as hypothesis-generating. Without a passive control group, neither finding can be attributed specifically to gaming rather than to changes associated with reading (*11*). After reading, the aperiodic exponent was flatter, the offset lower, and signal complexity higher, whereas these measures remained stable after gaming (Fig. 5, A to D); none of the within-group changes survived correction on its own.

The group difference was strongest during idea generation and was specific to the aperiodic component and fine-scale complexity (fig. S8). A flatter exponent has been associated with a shift in the excitation–inhibition balance toward excitation (*31*) and with higher arousal (*46*). Signal complexity varies with cortical state (*32, 47*). The change in the reading group most plausibly reflects an altered cortical state upon second exposure to the tasks and the recording context (*46*). In both groups, flattening was larger for tasks performed later in the post-test session than at pre-test, and it was unrelated to the interval between sessions (Supplementary Text, section S4). The absence of this change after gaming could reflect practice-related refinement of input filtering (*3, 7*) or a different task context, a question that a passive control group could resolve. Task-related changes often attributed to theta oscillations largely reflect shifts in the aperiodic slope (*30*), consistent with the absence of oscillatory group differences (fig. S8B). Because they were recorded during task performance after four weeks, these changes are more consistent with an altered frontal cortical state than with structural plasticity, which only neuroimaging could test (*41*). The lack of association between these EEG changes and behavioral change is expected given two frontal electrodes (*48*) and sample sizes far below those required to detect individual brain–behavior associations (*49*).

Gaming did not enhance divergent thinking beyond the practice effect observed with reading. Creative performance depends on the interplay of executive control, attention, and affect (*20, 25, 50*), and frontal complexity and the aperiodic spectrum during idea generation are related to idea originality (*26*). In this study, however, mean originality per idea did not change in either group; the preregistered summed score primarily reflected fluency (*39*), and changes in frontal measures were unrelated to changes in originality (fig. S8D). Therefore, although the frontal change after reading was most pronounced during idea generation (fig. S8C), it was not accompanied by increased originality. The numerically larger, nonsignificant gains after gaming were limited to speeded performance and inhibitory control, which are the demands most shared between hidden-object search and these tasks. This pattern is consistent with transfer restricted to shared processing demands (*14, 15*); larger studies are required to determine whether such small effects exist.

The age-dependent pattern in inhibitory control is a testable hypothesis rather than an established effect. In the continuous-age model, the group difference in Stroop interference increased with age and appeared within the preregistered age ranges (Fig. 3, A and B), but the three-way interaction did not survive correction across outcomes (Table 3). The pattern reflected increased interference among older readers rather than improvement among older gamers (Fig. 3A). Without a passive control group, three explanations remain open. Interference may have increased in older readers for reasons unrelated to gaming, gaming may have prevented an increase that would otherwise have occurred in older adults, or the pattern may partly reflect regression toward the mean. Regression toward the mean is plausible because older gamers started with higher interference, and the interference score, based on 30 trials, had low test–retest reliability (*r* = 0.34) (*40*). Age was also confounded with cohort and dose: the sample consisted mainly of younger and older adults, and older participants played more (Fig. 4A). Inhibitory functions are particularly susceptible to age-related decline (*18*), and executive-control training can yield near-transfer gains in older adults (*8, 19*). A confirmatory study that oversamples older adults and uses a reliable inhibition measure could therefore test this hypothesis directly (*1, 9, 16*).

Among the trait moderators, only openness moderated an intervention effect after correction: gaming increased digit span in participants with low openness (fig. S5A). This pattern resembles the compensation effects reported for other cognitive interventions (*27*), although baseline performance itself did not moderate any effect (Supplementary Text, section S6). This finding rests on a single test in a design not powered for moderation and requires replication. At baseline, originality was higher in participants with greater openness and a weaker fixed mindset, in line with previous findings (*28, 29*).

### Implications for evaluating commercial games

The present findings do not support promoting casual games as general cognitive enhancers. Four weeks of a popular hidden-object game did not improve processing speed, WM, spatial cognition, or divergent thinking more than an active control activity. This result agrees with consensus statements on brain-training claims (*5, 34*), with the small far-transfer effects reported in meta-analyses (*10, 12*), and with a recent synthesis showing that far transfer disappears once placebo effects and publication bias are controlled (*4*). Claims about the cognitive benefits of commercial games therefore require comparison with an active control condition; uncontrolled pre–post gains would overstate the benefits of this game (*11*). Despite the lack of cognitive enhancement, casual gaming was enjoyable, and older participants engaged more than instructed. This appeal may support sustained cognitive engagement in aging populations (*1, 16*), as tablet-based puzzle games have demonstrated for visual attention (*17*). Cognitive and social engagement are among the modifiable factors emphasized in current dementia-prevention recommendations (*51*). The high adherence of older participants suggests that casual games may serve as a practical vehicle for such engagement, provided they are promoted for enjoyment and activity rather than as cognitive treatment. Methodologically, portable EEG detected group differences in task-related cortical state in a study of this size (*52*).

### Limitations and risk mitigation

Each constraint of the design is listed below with the steps taken to address it. The study did not include a passive (no-contact) control group. Changes common to both groups therefore cannot be distinguished from retest and practice effects, and group differences cannot be attributed to a benefit of one activity rather than a cost of the other (*5, 11*). The active control condition matched screen exposure, testing schedule, and participant contact and thus isolated game-specific effects, which is the comparison needed to evaluate claims about a commercial game. Age was partly confounded with cohort and dose, as older participants played more; we therefore modeled age continuously and logged gameplay on the game server (Fig. 4A). All observed effects were smaller than the minimum detectable effects with 80% power (*d* = 0.46 for a two-group comparison and approximately *d* = 0.65 for a Time × Group contrast). To address this, we preregistered the confirmatory tests, reported effect sizes with confidence intervals and equivalence tests, and confirmed that the estimates agreed across mixed-effects models, preregistered age ranges, and ANCOVA (fig. S3A). Difference scores and WM indices had low test–retest reliability (fig. S3B) (*40*), but ANCOVA (*53*) and reliable-change analyses (*54*), which are less sensitive to this problem, led to the same conclusions (Supplementary Text, section S6). The gaming group rated its activity as more pleasant, so expectation and motivation effects cannot be ruled out (*11*). However, arousal ratings did not differ, and group differences were selective rather than uniform.

The durability of the effects beyond four weeks is unknown. The sample comprised paid, self-selected, and highly educated volunteers (45% held a university degree) and was neither balanced nor powered for sex-based comparisons. Sex was included as a covariate in all models and is reported disaggregated (fig. S4; data file S1). Reading time was not recorded. In the gaming group, logged playtime exceeded the instructed dose for most participants, varied considerably, and was unrelated to change in any outcome (fig. S6B). Because playtime was self-selected rather than assigned, this correlational analysis cannot establish a dose–response relationship. Group allocation alternated by participant number in enrollment order rather than following a concealed random sequence, and the analyses were not blind to group allocation ( *55*). Nevertheless, the groups were balanced on all measured baseline characteristics (Table 1), and adding enrollment order to the models did not change the intervention estimates (Supplementary Text, section S3). The study is reported according to the Transparent Reporting of Evaluations with Nonrandomized Designs (TREND) guidelines (*56*).

The AUT used a single, randomly selected object per session, which adds item-related variance to change scores (*39*). Originality was scored automatically with a large-language-model system that agrees closely with human ratings, including for non-English responses (*57, 58*), and identical scoring in both groups limited the influence of scoring error on group comparisons. The headband provided only four electrodes, which precluded source localization and network-level analyses (*48*), although consumer-grade headbands are increasingly validated for spectral research (*59*). The frontal effects held across ten cleaning and analysis specifications and in a permutation test (fig. S7), were not explained by differential changes in electrode contact (Supplementary Text, section S4), were consistent across task windows (Fig. 5E), and were absent at temporoparietal electrodes. Because recordings were obtained during task performance rather than at rest, state-related influences such as arousal and familiarity cannot be fully separated from trait-like change (*46*).

### Future directions and opportunities

These findings point to several directions for future research. Adequately powered confirmatory studies with a passive control group should oversample older adults, include delayed retests, and test the age-dependent effect on inhibitory control and the frontal aperiodic effect (*34*). Studies powered for moderation could clarify which individuals benefit from which activities, because only openness moderated an effect in this study and reliable individual change did not exceed chance (*27, 41*). Longer interventions combined with structural and functional neuroimaging could determine whether the frontal changes reflect transient adaptation or lasting plasticity (*41, 48*). High-density EEG with source reconstruction and resting-state recordings could localize the effects and, in sufficiently large samples, link neural and behavioral change in individuals (*48, 49*). Whole-brain and neurocomputational models may relate changes in frontal complexity to network efficiency and to the generation of original ideas (*7, 21, 26, 47*). Divergent-thinking tasks with several objects per session would also give more reliable estimates of idea quality (*39*). Game telemetry enables dose–response designs and comparisons across game genres (*8, 15, 23*).

Without an active control condition, gains shared with reading would have been attributed to gaming. Evaluations of commercial games, and the claims based on them, should rest on comparisons with active control conditions. The frontal group difference and the age-dependent pattern in inhibitory control provide specific hypotheses for adequately powered studies that include a passive control group.

## Materials and Methods

### Preregistration and ethics

The study was preregistered on the Open Science Framework before data collection (registration fyrx3, 16 April 2025; https://doi.org/10.17605/osf.io/beq43). The Ethics Committee of APOLLON Hochschule der Gesundheitswirtschaft, Bremen, Germany (reference EK250415), approved the study prior to data collection, and the study complied with all relevant ethical regulations, including the Declaration of Helsinki. All participants provided written informed consent.

### Participants

We recruited healthy adults through advertisements for a paid study. Laboratory sessions took place at the office of Playersjourney GmbH in Berlin, Germany, and participants received €200 after completing the second session. Exclusion criteria were a history of neurological or psychiatric disorders, substance abuse, sensory impairments, and medication affecting cognitive function. Two scheduled participants canceled at short notice and were replaced, yielding *N* = 150 (gaming *n* = 75, reading *n* = 75). The sample comprised young adults (18–24 years, *n* = 30), adults (25–60 years, *n* = 58), and older adults (61–81 years, *n* = 62). Participants self-reported their sex on the demographic form (female, male, or another option, with the possibility to decline). Sex was not considered in the study design, and the sample was neither balanced nor powered for sex-based comparisons (86 female and 62 male participants). Sex was included as a covariate in all models. Sex-based moderation analyses were not preregistered (fig. S4) and excluded the two participants who reported another option. Sex-disaggregated descriptive statistics are provided in data file S1. We collected data between 3 July and 30 October 2025. The preregistration specified the sample size (*N* = 150) without a formal power analysis. With 75 participants per group, a two-sided test at α = 0.05 had 80% power to detect a between-group difference of *d* = 0.46. A Time × Group contrast of change scores carries about twice the variance; the corresponding detectable effect was approximately *d* = 0.65, and three-way moderation effects (about 25 participants per cell) required approximately *d* = 1.1.

### Design and intervention

The study followed a two-group, pre–post design with alternating allocation (Fig. 1). Participants received consecutive numbers in enrollment order; odd numbers were assigned to the gaming group and even numbers to the reading group. Group (gaming, reading) was the between-subjects factor, and Time (pre-test, post-test) was the within-subjects factor. The gaming group installed the commercial hidden-object game June’s Journey (Wooga GmbH, Berlin, Germany) on their smartphones and was instructed to play its core gameplay (hidden-picture puzzles) for 70–90 min per week over four weeks. The game server logged gameplay. The reading group was instructed to read on a digital screen (online news, magazines, books, or e-books) for 70–90 min per week. This condition equated screen exposure while omitting game-specific demands.

### Procedure

Each laboratory session lasted approximately 1 h (Fig. 1A). The two sessions were separated by a median of 28 days (range 19–49 days), and the computerized battery, implemented in PsyToolkit (*60*), lasted a median of 36 min (range 19–69 min). Participants completed the battery in a randomized task order while EEG was recorded, and they completed demographic and trait questionnaires during the first session. During the intervention, participants rated their weekly experience of the assigned activity using the SAM (*61*) (valence and arousal, nine-point scales). At both sessions, they reported their cumulative experience with June’s Journey (1 = 0 h to 6 = more than 20 h). The experimenters who ran the laboratory sessions were not informed of participants’ group allocation.

### Cognitive battery

#### Stroop task

Participants identified the ink color of congruent or incongruent color words (5 practice and 30 test trials; response limit 6,000 ms) (*62*). Processing speed was indexed by the mean RT on correct test trials, and inhibitory control by the interference effect (incongruent minus congruent RT). *3-back task.* Participants indicated whether the current letter matched the letter presented three positions earlier (8 practice and 30 test trials, one-third targets; response limit 4,000 ms) (*63*). WM was indexed by *d′* with a log-linear correction (*42*). *Digit span.* Participants recalled digit sequences of increasing length (2–9 digits; 800 ms per digit), and the score was the length of the longest correctly recalled sequence (*64*). *Task switching.* Participants classified a diamond or square containing two or three dots by shape or by number, with the relevant dimension varying across trials (8 practice and 30 test trials; response limit 8,000 ms) ( *65*). Processing speed was indexed by the mean correct RT, and flexibility by the switch cost (switch minus repeat RT). *Mental rotation.* Participants selected which of two rotated figures matched a target (3 practice and 30 test trials; response limit 20 s) (*66*). Outcomes were accuracy and mean correct RT. *Attentional blink.* Two stimuli (50 ms each) were presented with one of 13 onset asynchronies, logged as signed values from −900 to 900 ms (0, ±100, ±196, ±280, ±430, ±590, and ±900 ms; table S1). Participants reported whether the target letter L was present (30 trials) (*67*). The outcome was the proportion of correct responses.

### Creative cognition and trait measures

Divergent thinking was assessed with the AUT (*35*). At each session, participants had 2 min to generate creative uses for a common object drawn at random from a set of 45, so that each participant received a different object in each session. Each response was rated for originality (1–5) using the Open Creativity Scoring with Artificial Intelligence (OCSAI) model, whose ratings correlate closely with human judgments (*57*) and remain accurate for non-English responses (*58*). We used these ratings to compare changes between groups, not to assess individual creative ability. Elaboration was the number of words per response. As preregistered, both scores were summed across responses. Because summed scores depend on the number of responses (*39*), we report mean originality per idea as the measure of originality and treat the summed score as a fluency-weighted composite. Openness was measured with the 12-item openness scale of the NEO Five-Factor Inventory (*68*) (Cronbach’s α = 0.72). Creative mindsets were measured with the Creative Mindsets Scale (*29*), translated into German for this study (growth, α = 0.41; fixed, α = 0.85). The Big Five Inventory-10 (*69*) and the short Freiburg Mindfulness Inventory (*70*) (α = 0.75) were also administered but were not part of the preregistered analyses (table S1).

### EEG recording, preprocessing and measures

We recorded EEG during both sessions using a four-channel dry-electrode headband (Muse S; Interaxon Inc.) with electrodes at AF7, AF8, TP9, and TP10. This system has been validated for event-related potential research (*52*). We inserted event markers online for each task and imported the recordings into EEGLAB (*71*). We corrected erroneous or missing markers and trimmed the recordings to the experimental period. The beginning and end of the AUT (2 min) and the in-laboratory game session were marked online; the start of each cognitive task was estimated from the behavioral log (Supplementary Text, section S4).

We median-centered the signals, band-pass filtered them between 1 and 45 Hz (fourth-order zero-phase Butterworth filter), and notch-filtered them at 50 Hz. Each task window was divided into non-overlapping 2-s epochs. We reconstructed samples lost during wireless transmission by interpolation during import; we identified these samples, along with flat or clipped samples, and rejected any epoch that contained them. We also rejected epochs if the peak-to-peak amplitude exceeded 200 µV, the largest sample-to-sample difference exceeded 50 µV, or the SD fell below 0.5 µV. Further epochs were rejected if any of four indices deviated by more than three robust SD from the median of that channel and window: the log-variance, muscle power (30–45 Hz), the line-noise ratio before notch filtering (49–51 Hz relative to 40–45 Hz; an index of electrode contact), and slow drift below 1 Hz (an index of movement). At AF7 and AF8, epochs containing eye blinks were also rejected. Blinks were defined as simultaneous same-sign deflections (0.5–6 Hz) exceeding five robust SD and 25 µV at both electrodes (*52*).

Power spectra were estimated using Welch’s method (*72*) for each channel and window with at least 15 clean epochs (30 s). We obtained the aperiodic exponent and offset by parameterizing the spectrum between 2 and 40 Hz without a knee (*37*) and excluded fits with R² < 0.80. Relative theta power was defined as 4–8 Hz power divided by 1–40 Hz power. Signal complexity was quantified with the Higuchi fractal dimension (*73*) (*k*max = 10) and, as a secondary measure, with the Lempel–Ziv complexity (*74*) of the median-binarized signal (*32*); both were averaged across up to 60 epochs per window. Measures were averaged across AF7 and AF8 (frontal) and across TP9 and TP10 (temporoparietal). We linked recordings to behavioral data via the recruitment identifier and computed all EEG measures from the same cleaned epochs.

Peak alpha frequency was the center frequency of the largest spectral peak between 7 and 13 Hz in the parameterized spectrum (*43*), estimated only when a peak was present in at least two windows. Oscillatory power was the mean aperiodic-corrected log-power in the theta (4–8 Hz), alpha (8–13 Hz), and beta (13–30 Hz) bands (*37*). Task reactivity was the difference between the mean of the six cognitive-task windows and the game or AUT window (*44*). Multiscale entropy was the sample entropy (*75*) (*m* = 2, *r* = 0.15 SD of the standardized signal) at scales 1–10 (3.9–39 ms) (*76*), computed from up to 30 s of clean data per window. To avoid discontinuities from rejected epochs, we counted template matches only within runs of temporally contiguous clean epochs after coarse-graining and pooled them across runs; no template spanned a gap. Entropy was summarized as fine (scales 1–3) and coarse (scales 6–10) entropy. Connectivity was the weighted phase-lag index (*45*) for the theta, alpha, and beta bands, computed across epochs clean in both channels and averaged into frontal interhemispheric (AF7–AF8), temporoparietal interhemispheric (TP9–TP10), and fronto-temporoparietal (four cross-pairs) connections. We analyzed these measures with the same mixed-effects model as the primary measures, with false-discovery-rate correction within each family (four oscillatory measures, four reactivity indices per region, four entropy measures, and nine connectivity measures).

### Data processing

All scores were computed from trial-level data, excluding practice trials; RT measures were based on correct responses. Questionnaire scores were computed after reverse-coding negatively keyed items. Weekly playtime was calculated as total logged core-gameplay time divided by the number of days between sessions, then multiplied by 7. Variables were coded according to the study codebook (table S1). Demographic and session metadata (visit dates, task timestamps, and randomized task order) were cross-checked with the behavioral dataset; group, age, sex, education, screen time, and game experience matched across all 300 records. All datasets were linked through the recruitment identifier (Supplementary Text, section S1).

### Statistical analysis

As preregistered, each outcome was analyzed using a two-level linear mixed-effects model with sessions nested within participants (Supplementary Text, section S3). Outcomes were standardized to the pooled pre-test mean and SD. Each model included Time, Group, and age (centered and scaled per decade), all their interactions, sex and education as covariates, and a random intercept for participants. The Time × Group interaction tested the cognitive hypothesis, and the Time × Group × Age interaction tested age dependence. Moderation analyses added openness, growth mindset, or fixed mindset (*z*-standardized) and their interactions with Time and Group in separate models that controlled for Age × Time (fig. S5). The multivariate test of the cognitive hypothesis was a multivariate analysis of variance of standardized change scores for all 11 outcomes, with Group, age, and their interaction as predictors. The false discovery rate was controlled across the 11 outcomes within each family of tests (*77*), and all tests were two-sided. Within-group pre–post changes were tested with paired t-tests, corrected across 22 tests (11 outcomes × 2 groups).

To distinguish evidence of absence from absence of evidence, we tested whether each Time × Group effect was equivalent to zero using two one-sided tests with equivalence bounds of ±0.30 pre-test SD (*38*). These bounds correspond to the smallest effect of interest derived from meta-analyses of game-based and computerized cognitive training (*6, 10*). We also report the smallest equivalence bound supported by each outcome (the larger absolute limit of the 90% confidence interval). These equivalence analyses were not preregistered. Robustness analyses comprised (i) re-estimation within the preregistered age ranges (18–26 and 60–80 years, *n* = 119); (ii) ANCOVA of post-test scores adjusted for pre-test scores, which can be biased in nonrandomized designs (*53*) and therefore served only as a sensitivity analysis; (iii) models without age interactions; (iv) models with participant number (enrollment order, *z*-standardized) and its interactions with Time and with Time and Group, to test for drift during enrollment; (v) simple effects at selected levels of age and the moderators; and (vi) test–retest reliability (pre–post correlation in the reading group) (fig. S3; table S2). Analyses were conducted in Python using statsmodels (*78*).

We tested the neural hypothesis using the same mixed-effects model applied to the EEG measures, both for the average across all eight task windows and for each window separately. We applied false-discovery-rate correction across the four primary measures (aperiodic exponent, aperiodic offset, fractal dimension, and relative theta power) for the average and across the 32 tests for the window-specific estimates. We tested sex moderation by adding the Time × Group × Sex interaction (female versus male; Supplementary Text, section S4). An ANCOVA of post-test values adjusted for pre-test values served as a sensitivity analysis. Robustness to cleaning and analysis choices was assessed using a multiverse approach (*79*) by re-estimating the primary model under nine alternative specifications (fig. S7): (i) blink epochs retained; (ii) initial amplitude- and variance-based cleaning only; (iii) aperiodic fit over 2–25 Hz; (iv) aperiodic fit over 1–40 Hz; (v) the first 15 clean epochs of each window (equal data in both sessions); (vi) window-averaged data-quality measures (muscle power, blink rate, number of clean epochs, line-noise ratio, interpolated fraction, and drift) as covariates; (vii) exclusion of participants whose change score deviated by more than 3 SD from the mean; (viii) participants with valid data in all eight windows at both sessions; and (ix) exclusion of the 10% of sessions with the highest line-noise ratio.

To test whether the differential change in electrode contact explained the effects, we related the change in the line-noise ratio to the change in each EEG measure within each group and adjusted participant-level change scores accordingly. The primary estimates were also tested using a permutation test (1,000 random reassignments of group labels across participants) and re-estimated after leaving out one task window at a time. Within-group changes were tested with paired t-tests, with corrections for the eight tests in each window. We tested associations between changes in frontal EEG and corresponding behavioral scores using Spearman correlations within each group and by examining the Group × ΔEEG interaction in linear regression; each set was corrected across 36 tests (fig. S8D).

### Complementary analyses

The following analyses were not specified in the preregistration; they complement and stress-test the confirmatory tests. We computed composites by z-standardizing each score to the pooled pre-test mean and SD, reversing the sign of RTs, and averaging across measures; higher values indicate better performance. The speed composite comprised Stroop, task-switching, mental rotation, 3-back, and attentional blink RTs; the capacity composite comprised 3-back *d′*, digit span, and accuracy in mental rotation, attentional blink, and task switching. Composites were analyzed with the mixed-effects model described above. Age and sex were examined jointly in a model including the Time × Group × Age, Time × Group × Sex, and Time × Group × Age × Sex interactions (female versus male), excluding the two participants who reported another option. We tested within-group changes in each age group with paired t-tests, corrected across 66 tests, and estimated intervention effects within age groups with ANCOVA. Within the gaming group, we assessed associations between weekly gameplay, SAM ratings, and in-game behavior and standardized change scores using Spearman correlations. The composite defined from preliminary EEG analyses comprised the primary scores of the four tasks that had shown preliminary frontal EEG effects. Its rank among all 35 four-task composites of the seven primary task scores served as a selection-adjusted *P* value (fig. S6A). The literature search (fig. S1) used the PubMed E-utilities interface on 5 December 2026, restricted to titles and abstracts and to publication years up to 2025.

The AUT component analysis used the idea segmentation applied by OCSAI when scoring originality (number of scored responses per session), which was available for all 300 sessions. Responses were in German in 292 sessions, in English in 7, and in both languages in 1. Fluency was the number of responses; mean originality was the sum of originality divided by fluency; and words per idea was the sum of word counts divided by fluency. All 150 participants were included. We analyzed the components using the mixed-effects model described above, with false-discovery-rate correction across the three components and the six within-group tests.

In the signal detection analysis of the 3-back task, hits were correct responses to targets and false alarms were incorrect responses to non-targets; timed-out non-target trials were excluded. Sensitivity (*d′*) and criterion (*c*) were computed with the log-linear correction (*42*). The distributions in Fig. 4, B and C, are unit-variance Gaussians separated by the mean *d′*, with the criterion at *d′*/2 + *c* (Supplementary Text, section S5).

Further moderators were the Big Five Inventory-10 traits, mindfulness, education, screen time, prior game experience, and the interval between sessions, each *z*-standardized. We tested them with the mixed-effects model described above, with false-discovery-rate correction across all 130 tests. Baseline-dependent effects were tested with ANCOVA models including the Pre-test × Group interaction (*53*). We defined reliable change as a reliable change index above 1.96 after subtracting the mean change in the reading group, with the SE of the difference derived from the test–retest reliability in the reading group (*54*). Proportions of responders were compared with Fisher’s exact tests (Supplementary Text, section S6).

### Implementation of the preregistered plan

We implemented the preregistered plan as registered, with the following documented adaptations; table S2 pairs each with its rationale and its consequence for inference. Given that the recruited sample spanned the adult lifespan, we modeled age continuously and analyzed the preregistered age ranges (18–26 and 60–80 years) as a robustness check. With two measurement occasions, random slopes for Time are not identifiable; the models estimated random intercepts only. The sample size was set to *N* = 150 without a formal power analysis, and participants were instructed to engage in their activity for 70–90 min per week rather than the registered approximately 90 min. Analyses were not conducted blind, as group membership was coded in the dataset. The preregistration referred to neuroplastic changes in prefrontal oscillatory responses without specifying EEG parameters, as previous gaming studies had not established which parameters change (*36*). We characterized frontal activity using aperiodic parameters, fractal dimension, and relative theta power, because aperiodic activity confounds conventional estimates of oscillatory power (*37*). The other EEG measures, the signal detection measures, the further moderators, reliable change, and brain–behavior associations were not specified in the preregistration.

## Supplementary Materials

This PDF file includes: Supplementary Text (sections S1 to S6), Figs. S1 to S8, Tables S1 and S2, and References (80–87). Other Supplementary Material for this manuscript includes data files S1 to S3.

## Acknowledgments

We thank all participants for their time and commitment. We thank Wooga GmbH for providing the server logs of gameplay by the participants in the gaming group during the four-week intervention period; no data from other players of June’s Journey were used. We also thank Muriel Fischer for her assistance with data collection and preparation, and Carlos Coronel-Oliveros and Tomás Berjaga-Buisan for their contributions to the EEG discussion.

## Funding

This study was funded by Wooga GmbH, Berlin, Germany, through a research contract with Playersjourney GmbH (contract no. 4FC7121A-7A97-4BD2-A9EA-CDABBBE43143). The funder had no role in study design, data collection, data analysis, interpretation, manuscript writing, or the decision to publish. The research team informed the funder of the study’s progress after data collection.

## Author contributions

Conceptualization: R.K. and C.S. Methodology (study design): R.K., C.S., G.K., and S.A. Investigation (data collection): J.D. Formal analysis: J.D. and R.K. Funding acquisition and Resources: R.K. and C.S. Visualization: R.K. Supervision: R.K. Writing – original draft: R.K. Writing – review and editing: R.K., C.S., G.K., S.A., and J.D. All authors approved the submitted version of the manuscript.

## Competing interests

Wooga GmbH, the developer of the game used in this study, funded the study through a research contract with Playersjourney GmbH. C.S. is affiliated with Playersjourney GmbH. J.D. was employed by Playersjourney GmbH as a researcher on this project, and this contract funded his position. The remaining authors declare no competing interests.

## Data and materials availability

All data needed to evaluate the conclusions in the paper are present in the paper and/or the Supplementary Materials. The preregistration is available at https://doi.org/10.17605/osf.io/beq43. Numerical values for all figures (data file S1), the de-identified behavioral data, per-recording EEG measures and data-quality indices, study codebook, and demographic and session metadata (data file S2), and the analysis code for all behavioral and EEG analyses and figures (data file S3) are provided with the journal submission and are available from the corresponding author upon request. The raw and cleaned EEG recordings (about 1.3 GB) are available from the corresponding author upon request.

