## Supplementary Materials for "Gaming or practice? A lifespan study of a hidden-object game"

[1]Playersjourney GmbH, Berlin, Germany. [2]Department of Life Sciences, University of Trieste, Trieste, Italy. [3]Institute of Music, School of Linguistics and Cultural Studies, Carl von Ossietzky Universität Oldenburg, Oldenburg, Germany. [4]gamelab.berlin, Cluster of Excellence “Matters of Activity”, Humboldt-Universität zu Berlin, Berlin, Germany. [5]School of Business, Social & Decision Sciences, Constructor University, Bremen, Germany.

*Corresponding author: Radwa Khalil (rkhalil@constructor.university)

ORCID: Jakob Dötter 0009-0005-7925-6897; Sergio Agnoli 0000-0003-3004-7988; Gunter Kreutz 0000-0001-9586-241X; Christian Stein 0000-0001-7796-2951; Radwa Khalil 0000-0003-2632-8306


This PDF file includes: Supplementary Text (sections S1 to S6), Figs. S1 to S8, Tables S1 and S2, and References (80–87). Other Supplementary Material for this manuscript includes data files S1 to S3.

### Supplementary Text

#### S1. Data sources, preparation, and codebook

Three data sources were combined. The behavioral dataset was exported from PsyToolkit (*60*). The game developer provided the in-game telemetry (core gameplay time, decoration movements, in-game resources, and an expert rating of island decorations). The demographic and session metadata file contained visit dates, task end times, the start and end of the Alternate Uses Task, total battery duration, and randomized task order. Variables were coded according to the study codebook (table S1).

All sources were linked through the recruitment identifier (participant number, group letter, and session), which was identical across datasets. The spreadsheet's sequential participant numbering was not used. Participants 9 and 94 canceled late and were replaced by participants 151 and 152. Group labels were verified with the June's Journey experience item and with the presence of gameplay logs, which occurred only in the gaming group. The metadata agreed with the behavioral dataset for all 300 records on group, age, sex, education, screen time, and experience with June's Journey.

All task scores were recomputed from trial-level data. We did not use summary columns from the exported spreadsheet because locale-dependent number formatting corrupted several precomputed averages. Practice trials were excluded from all scores, and response time (RT) measures were computed from correct test trials only.

The second session followed the first after a median of 28 days (range 19–49 days). The computerized battery lasted a median of 36 min (range 19–69 min), and each of the six cognitive tasks was presented first in 42–54 of the 300 sessions. Both groups were instructed to engage in their assigned activity for 70–90 min per week. We collected weekly Self-Assessment Manikin ratings for up to four weeks in the gaming group and up to six weeks in the reading group, depending on the interval between sessions.

#### S2. Task and questionnaire scores

Task parameters and outcome definitions are described in Materials and Methods. For the 3-back task, the hit rate $H$ and the false-alarm rate $F$ were corrected with the log-linear rule, $H = (\text{hits} + 0.5)/(\text{targets} + 1)$ and $F = (\text{false alarms} + 0.5)/(\text{non-targets} + 1)$. Sensitivity was computed as $d' = z(H) - z(F)$ (*42*). Stroop interference was the difference between mean correct RT on incongruent and congruent trials (*62*), and the switch cost was the difference between mean correct RT on switch and repeat trials (*65*).

Originality in the Alternate Uses Task (AUT) was rated per response with the Open Creativity Scoring with Artificial Intelligence (OCSAI) model (range 1–5) (*57*). The model remains accurate for non-English responses (*58*). As preregistered, ratings were summed across responses. The summed score depends on the number of responses (*39*); mean originality per idea (summed originality divided by the number of scored responses) served as the originality outcome. Elaboration was the summed word count.

Openness (NEO Five-Factor Inventory, 12 items) (*68*), growth and fixed creative mindsets (five items each) (*29*), the Big Five Inventory-10 (*69*), and the short Freiburg Mindfulness Inventory (14 items) (*70*) were scored as item means after reverse-coding of negatively keyed items. Inter-item correlations confirmed that negatively keyed items were coded in the scale direction. Internal consistency was $\alpha = 0.72$ (openness), $\alpha = 0.41$ (growth mindset), $\alpha = 0.85$ (fixed mindset), and $\alpha = 0.75$ (mindfulness). All questionnaires were completed once, at the first session.

#### S3. Statistical models

For participant $i$ at session $t$, the preregistered model was $y_{it} = \beta_0 + \beta_1\text{Time} + \beta_2\text{Group} + \beta_3\text{Age} + \beta_4\text{Time}\times\text{Group} + \beta_5\text{Time}\times\text{Age} + \beta_6\text{Group}\times\text{Age} + \beta_7\text{Time}\times\text{Group}\times\text{Age} + \beta_8\text{Sex} + \beta_9\text{Education} + u_i + \varepsilon_{it}$, where $u_i$ is a participant-specific random intercept. Outcomes were standardized to the pooled pre-test mean and standard deviation (SD). $\beta_4$ expresses the differential pre–post change of the gaming group in pre-test SD units at the sample mean age, and $\beta_7$ the change in this effect per decade of age. Moderation models replaced Age with the standardized trait in the three-way interaction and retained Time×Age as a covariate. Models were estimated by restricted maximum likelihood in statsmodels (*78*). The false discovery rate was controlled across the 11 outcomes within each family of tests (*77*). Analyses of covariance regressed post-test scores on pre-test scores and group (*53*), and we tested equivalence with two one-sided tests (*38*).

*Enrollment order.* As allocation alternated by participant number, drift during enrollment was tested by adding participant number ($z$-standardized) and its interaction with Time to each behavioral model and, in a second model, its interaction with Time and Group. The Time × Group estimates changed by at most 0.006 pre-test SD, and no Time × Group × enrollment-order interaction was significant (all $P \geq 0.15$). Baseline age, education, and sex did not differ between groups within early, middle, or late enrollment (Group × enrollment tertile, all $P \geq 0.075$).

#### S4. EEG task windows, cleaning, and robustness checks

*Task windows.* We inserted six markers online into the electroencephalography (EEG) recordings: the start and end of the Alternate Uses Task, the cognitive battery, and the in-laboratory June's Journey session. Because the Alternate Uses Task lasted 2 min, its end was set 120 s after its start. For the cognitive tasks, the behavioral log provided only end times. Start times were estimated by dividing the interval preceding each end time between consecutive tasks (50:50 for the first task and 40:60 for subsequent tasks) and were constrained to lie before the end of the battery. We repaired duplicate, missing, or misplaced markers before analysis and split recordings containing more than one participant. We assigned standard 10–05 positions to TP9, AF7, AF8, and TP10 (*71*); the headband has been validated against research-grade EEG (*52*).

*Cleaning.* The headband transmits EEG wirelessly, and we reconstructed samples lost in transmission during import using shape-preserving piecewise cubic interpolation. Interpolated stretches are smoother than recorded EEG and can lower complexity estimates. We therefore identified them as runs of at least six samples with a vanishing fourth difference, together with flat or clipped samples (0.2–1% of samples per recording), and rejected every 2-s epoch that contained them. Accelerometer, gyroscope, and electrode-contact channels were not available in the imported data. Contact quality, movement, and muscle activity were therefore estimated from the EEG itself: the line-noise ratio (49–51 Hz relative to 40–45 Hz before notch filtering), slow drift (peak-to-peak amplitude below 1 Hz), and muscle power (30–45 Hz). Epochs deviating by more than three robust SD from the median of the channel and window on any of these indices were rejected. Eye blinks were detected as simultaneous same-sign deflections (0.5–6 Hz) exceeding five robust SD and 25 µV at both AF7 and AF8, and epochs containing a blink were removed at the frontal electrodes. We obtained aperiodic parameters using spectral parameterization (*37*). The per-window data-quality measures are provided in data file S2. Cleaned epochs for each recording, indexed within their task windows, are available from the corresponding author upon request.

*Validity of the four-channel headband.* The Muse headband records from two frontal (AF7, AF8) and two temporoparietal (TP9, TP10) dry electrodes. It has been validated against research-grade systems for event-related potentials (*52*) and for spectral power and frontal asymmetry (*80*). It has also been used for rapid mobile assessment of brain performance (*81*) and is the most frequently used consumer-grade device in published research (*59*). Four electrodes preclude source localization and connectivity analyses beyond electrode pairs. We therefore restricted inference to the frontal pair and used the temporoparietal pair as a within-device comparison. Preprocessing was minimal, automated, and fully reported (*82, 83*).

*Robustness framework.* The ten cleaning and analysis specifications (fig. S7) form a multiverse of defensible analytic choices (*79*), summarized as a specification curve (*84*). We varied the aperiodic fit frequency range, given that the fit range influences aperiodic estimates (*85, 86*), and we also tested the primary estimates with a permutation test of group labels (*87*).

*Electrode contact.* The line-noise ratio increased at post-test in the reading group (mean change 0.30, versus 0.00 in the gaming group). Within the reading group, its change was unrelated to change in the aperiodic exponent ($\rho = -0.07$, $P = 0.59$), the aperiodic offset ($\rho = -0.01$, $P = 0.95$), and the fractal dimension ($\rho = 0.06$, $P = 0.63$). Adjusting participant-level change scores for change in the line-noise ratio (together with age, sex, and education) left the group differences in the exponent ($b = 0.38$, $P = 0.032$) and the offset ($b = 0.54$, $P = 0.017$) significant. The estimate for the fractal dimension was $b = -0.33$ ($P = 0.055$). The indirect effects through the line-noise ratio were small, and their bootstrap 95% confidence intervals (2,000 resamples) included zero (exponent, 0.06 [−0.01, 0.16]; offset, 0.06 [−0.02, 0.18]; fractal dimension, −0.06 [−0.19, 0.01]). Adjusting simultaneously for change in all six data-quality measures (line-noise ratio, muscle power, drift, blink rate, retained epochs, and interpolated fraction) reduced the estimates (exponent, $b = 0.30$, $P = 0.046$; offset, $b = 0.38$, $P = 0.053$; fractal dimension, $b = -0.24$, $P = 0.11$).

*Narrow spectral peak and enrollment order.* A narrow peak at 21–21.5 Hz appeared in the frontal spectra of about half of the recordings, in all task windows, groups, and sessions (Fig. 5, A and B, in the main text). Its width of about 1 Hz, much narrower than that of brain rhythms, indicates a technical origin such as device or environmental interference. Its change did not differ between groups ($P = 0.34$) and was unrelated to change in the exponent, offset, or fractal dimension in either group (all $|\rho| \leq 0.06$). Adjusting for it left the group differences unchanged (exponent, $P = 0.014$; offset, $P = 0.009$; fractal dimension, $P = 0.035$). Adding enrollment order did not alter the EEG group differences (Group × enrollment order, all $P \geq 0.55$).

*Task position and session interval.* Task order was randomized anew in each session. In a window-level mixed model of change scores with a random intercept for participants, flattening of the exponent and reduction of the offset were larger for tasks that moved to a later position at post-test (exponent, $b = -0.04$ SD per position, $P = 0.023$; offset, $b = -0.07$, $P < 0.001$). This relation did not differ between groups (Group × change in position, all $P \geq 0.07$). Accounting for task position left the group differences unchanged (exponent, $b = 0.45$, $P = 0.004$; offset, $b = 0.54$, $P = 0.003$; fractal dimension, $b = -0.36$, $P = 0.022$; six cognitive-task windows). The interval between sessions (median 28 days) was unrelated to change in the EEG measures in either group (all $|\rho| \leq 0.22$, all $P \geq 0.06$) and did not moderate the group differences (Group × interval, all $P \geq 0.83$).

*Sex.* Among the secondary EEG measures, the only interaction that survived correction was a Time × Group × Sex effect on frontal oscillatory beta power ($q = 0.026$). In female participants, beta power increased after reading ($d = 0.50$, $P = 0.001$) but not after gaming ($d = -0.01$, $P = 0.910$); in male participants, the groups did not differ ($P = 0.296$).

#### S5. Signal detection analysis

In the 3-back task, one-third of the 30 test trials were targets (the letter presented three trials earlier). Responses were classified as hits (correct responses to targets), misses (incorrect or timed-out responses to targets), false alarms (incorrect responses to non-targets), and correct rejections (correct responses to non-targets); timed-out non-target trials were excluded. We corrected hit and false-alarm rates with the log-linear rule. Sensitivity was computed as $d' = z(H) - z(F)$ and the response criterion as $c = -[z(H) + z(F)]/2$ (*42*). This $d'$ correlated $r = 0.98$ with the preregistered $d'$, in which timed-out non-target trials counted as false alarms. The attentional blink task was not analyzed in signal detection terms because the exported data contain the accuracy of each trial but not the response given, so hits and false alarms cannot be separated.

#### S6. Individual differences in intervention response

We examined ten further moderators: the five Big Five Inventory-10 traits (*69*), mindfulness (*70*), education, daily screen time, prior experience with June's Journey, and the number of days between sessions. Each moderator was $z$-standardized at baseline and entered, with its interactions with Time and Group, into the mixed-effects model. The model also included Time × Age, sex, and education; education was omitted as a covariate when it served as the moderator. The 13 outcomes were the 11 behavioral outcomes and the frontal aperiodic exponent and fractal dimension averaged across task windows; $q$ values were computed across all 130 tests.

We tested baseline-dependent effects, that is, compensation or magnification (*41*), by regressing post-test scores on pre-test scores ($z$-standardized), Group, and their interaction, with age, sex, and education as covariates (*53*). For the responder analysis, all outcomes were oriented so that positive values indicate better performance. The reliable change index was the individual change minus the mean change of the reading group, divided by the standard error of the difference, $s\sqrt{[2(1 - r)]}$, where $s$ is the pre-test SD, and $r$ is the test–retest correlation in the reading group (*54*). Values above 1.96 (improvement) or below −1.96 (deterioration) were classified as reliable change.

*Results.* Five of the 130 moderation tests reached $P < 0.05$ (6.5 expected by chance), and none survived correction (all $q \geq 0.44$). No Pre-test × Group interaction was significant (all $P \geq 0.076$, all $q \geq 0.61$). Gains therefore did not depend on baseline performance (neither compensation nor magnification). Reliable improvement occurred in 0–8% of participants per outcome in the gaming group and in 0–5% in the reading group. Reliable deterioration occurred in 0–7% in either group. Responder proportions did not differ between groups for any outcome (Fisher's exact tests, all $P \geq 0.12$, all $q \geq 0.81$). Individual differences in response to the intervention were limited to the openness moderation of digit span reported in the main text.

**Table S1. Summary of the study codebook**

| Variable | Coding | Source |
| --- | --- | --- |
| VP_ID_1 | Participant number, group letter (E, gaming; C, reading) and session (1, pre-test; 2, post-test); used to link all data sets | Behavioral data, metadata, EEG |
| Session | 1 = pre-test; 2 = post-test (19–49 days later; median 28) | Behavioral data, metadata |
| Group | Experiment (gaming) or Control (reading) | Behavioral data, metadata |
| gender | Self-reported sex: 0 = male; 1 = female; 2 = another option; 3 = declined (never chosen) | Behavioral data, metadata |
| age; Age Group | Years (18–81); 18–24, 25–60 and 61–81 years | Behavioral data, metadata |
| education | Highest qualification, 1 (no school-leaving certificate) to 9 (doctorate) | Behavioral data, metadata |
| screentime | Average daily screen time, 1 (a few minutes) to 8 (more than 10 h) | Behavioral data, metadata |
| experience_JJ | Cumulative experience with June’s Journey, 1 (0 h) to 6 (more than 20 h); reported at both sessions | Behavioral data, metadata |
| Task trials | Status per trial (1 = correct; 2 = incorrect; 3 = timed out), response time (ms), stimulus attributes (Stroop congruency, 3-back target, task-switch repetition or switch, and attentional blink onset asynchrony, logged as 13 signed values from −900 to 900 ms) and maximum correct digit span | Behavioral data |
| Task timestamps | End time of each task, start and end of the Alternate Uses Task, battery start, end and duration, and task order | Metadata |
| Questionnaires | Item scores of the Big Five Inventory-10 (1–5), NEO Five-Factor Inventory openness scale (1–5), short Freiburg Mindfulness Inventory (1–4) and Creative Mindsets Scale (1–5), with reverse-coded items recoded | Behavioral data |
| Alternate Uses Task | Originality (sum of OCSAI ratings of 1–5 per response) and elaboration (sum of words per response) for one of 45 objects drawn at random | Behavioral data |
| Gameplay | Total core-gameplay time (min), days between sessions, daily playtime, decoration movements, in-game resources (flowers) and expert-rated creative decoration (0/1) | Game telemetry |
| Self-Assessment Manikin | Weekly valence (1, very unpleasant, to 9, very pleasant) and arousal (1, calm, to 9, frantic) for the assigned activity | Behavioral data |

Summarized from the study codebook (Codebook Variable Explanations) and the demographic and session metadata file. OCSAI, Open Creativity Scoring with Artificial Intelligence.

**Table S2. Preregistered plan and its implementation**

| Aspect | Preregistration | Implemented | Rationale and consequence |
|---|---|---|---|
| Group allocation | Registered as an experiment in which the researcher randomly assigns treatments; randomization procedure not specified | Alternating allocation by participant number in order of enrollment (odd numbers, gaming; even numbers, reading) | No concealed random sequence; groups balanced on all baseline characteristics (Table 1 in the main text); addressed in the Limitations |
| Sample size | $N = 150$ (an earlier draft stated $N = 200$); no formal power analysis | $N = 150$ (75 per group); two late cancellations replaced | Sensitivity analysis reported (detectable $d = 0.46$; Time × Group ≈ 0.65); equivalence tests added |
| Age range | 18–26 and 60–80 years | 18–81 years, including 58 participants aged 25–60 years and one aged 81 years | Age modeled continuously; preregistered age ranges analyzed as a robustness check (fig. S3A) |
| Intervention dose | About 90 min of activity per week | 70–90 min per week instructed; logged gameplay mean 122 min per week | Dose reported; logged gameplay unrelated to change (fig. S6B; correlational) |
| Blinding of analysts | Personnel analyzing the data unaware of group allocation | Not blinded; group was coded in the recruitment identifier | Scripted analyses of all preregistered outcomes; data and code shared |
| Random-effects structure | Random intercepts and slopes | Random intercepts only | Random slopes for Time are not identifiable with two occasions |
| Originality score | Summed originality across responses | Mean originality per idea as the originality outcome; summed score reported as a fluency-weighted composite | Summed score depends on the number of responses; all components reported |
| EEG outcomes | Neuroplastic changes in prefrontal oscillatory responses; no parameters or direction specified | Aperiodic exponent and offset, Higuchi fractal dimension, and relative theta power; two-sided tests | Aperiodic activity confounds oscillatory power; oscillatory power reported as secondary |
| EEG preprocessing | Not specified | Full cleaning (signal loss, muscle, contact, movement, and blink artifacts) | Robustness across ten cleaning and analysis specifications (fig. S7) |
| Questionnaires | Openness and creative mindsets | Big Five Inventory-10 and Freiburg Mindfulness Inventory added | Analyzed only as further moderators |
| Complementary analyses | Not specified | Composites, signal detection, further moderators, reliable change, multiscale entropy, connectivity, equivalence tests | All labeled as not preregistered and corrected within families |
| Compensation | Text states both €200 per hour and €200 in total | €200 in total after the second session | Wording inconsistency in the registration; no consequence for the analyses |

Preregistration: Open Science Framework registration fyrx3 (https://doi.org/10.17605/osf.io/beq43).

### Supplementary Figures

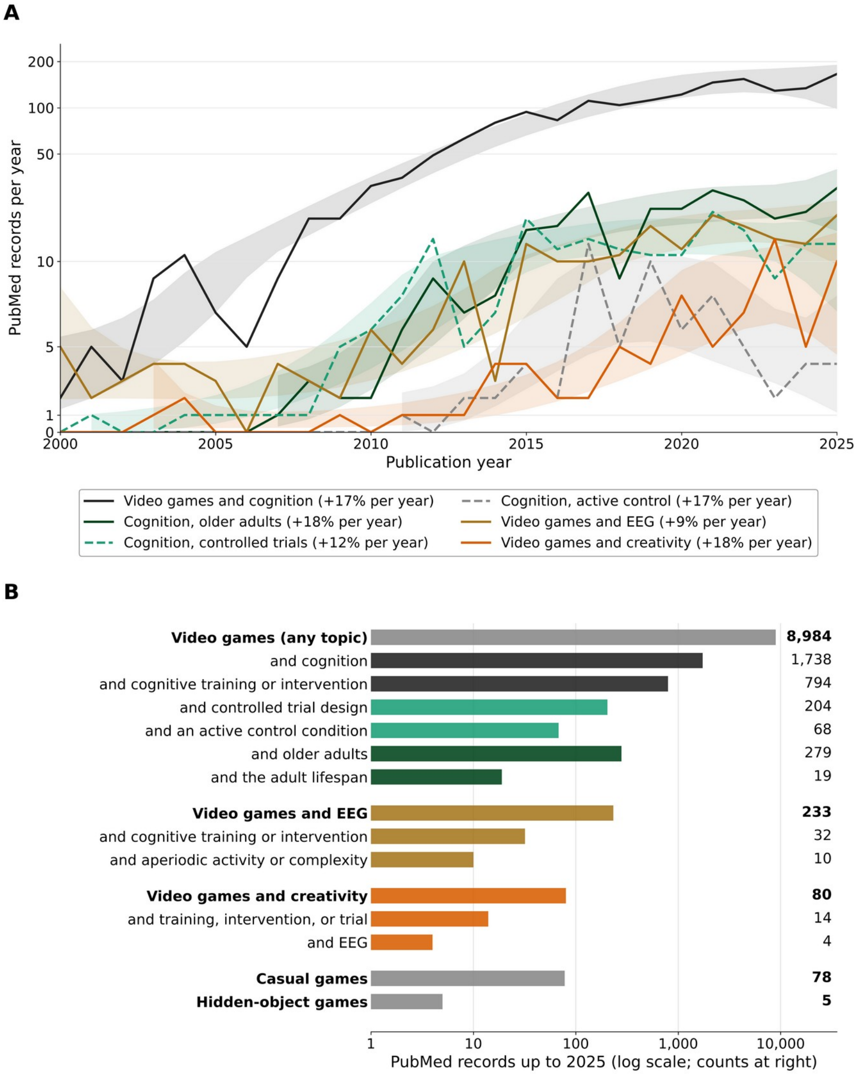


**Fig. S1. Research landscape on video games, cognition, creativity, and EEG.** (**A**) PubMed records per year (2000–2025; symmetric-logarithmic scale) on video games and cognition; the subset in older adults; controlled trials and studies with an active control condition on video games and cognition; video games and EEG; and video games and creativity. Shading shows the 95% confidence band of the smoothed trend (negative binomial regression on a cubic B-spline of year, from the first year with a record); the legend gives the average annual growth from a log-linear negative binomial model (2000–2025). (**B**) Total records up to 2025 for nested topic combinations (logarithmic scale; counts at right); bars of the same color belong to the same base search. Searches were run in titles and abstracts with the PubMed E-utilities interface on 5 December 2026. The base term was ("video game" OR videogame OR "computer game" OR "digital game" OR "casual game" OR "mobile game"), combined with cogniti; training OR intervention; randomized controlled trial or controlled clinical trial (publication type); "active control"; "older adult" OR aging OR ageing OR elderly; lifespan OR "life span" OR "adult lifespan"; EEG OR electroencephalogra; aperiodic OR "1/f"

OR "fractal dimension" OR complexity; and creativ OR "divergent thinking". Counts are indicative: they include reviews and studies of other populations and are not a systematic review. EEG, electroencephalography.

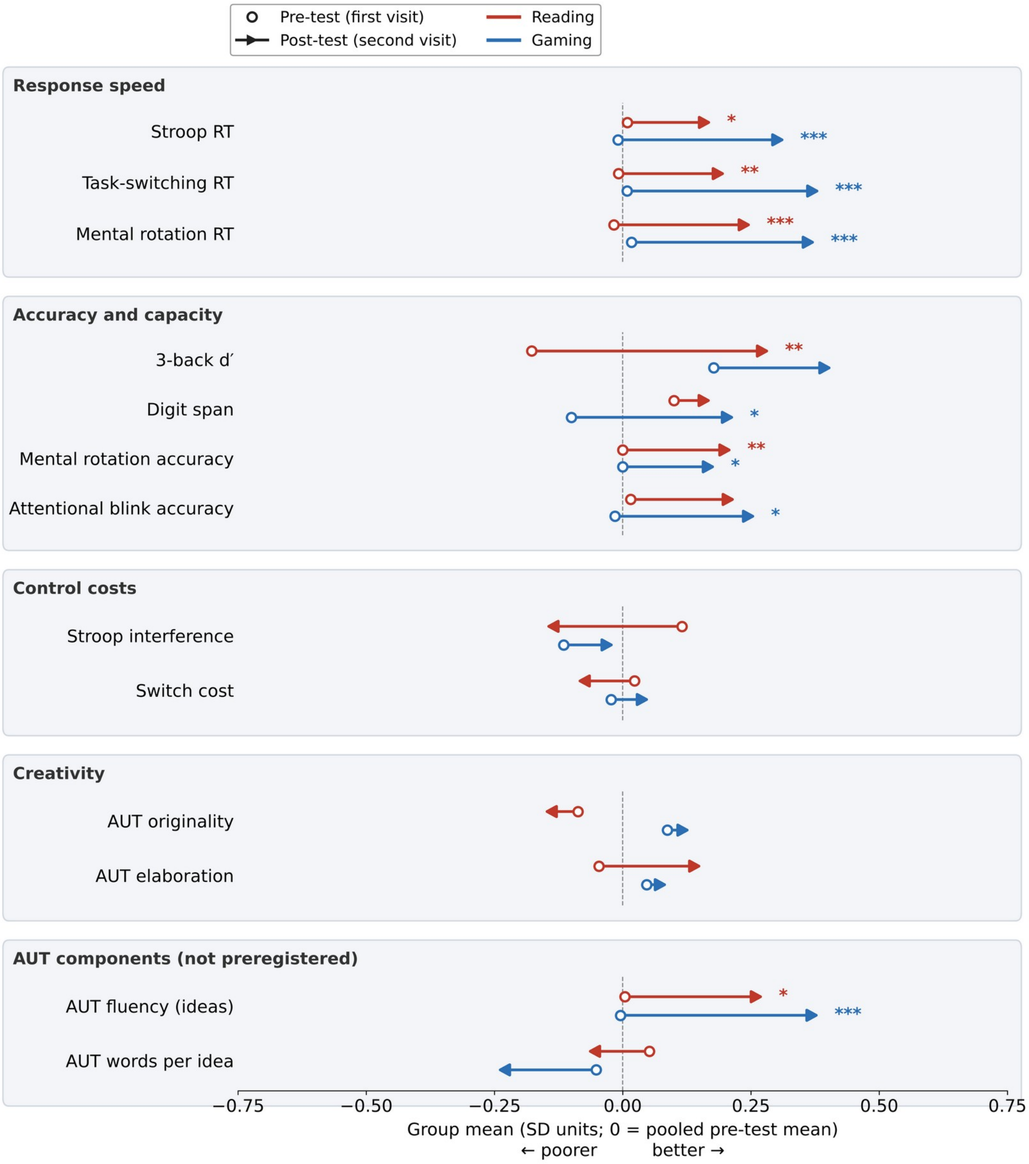


**Fig. S2. Change from the first to the second laboratory visit on a common scale.** For each outcome and group, the open circle marks the pre-test mean, and the arrowhead marks the post-test mean, both expressed in pre-test SD units relative to the pooled pre-test mean (0, dashed line). Response times and control costs are sign-reversed; arrows pointing to the right indicate improvement for every outcome; arrow length is the mean change. Reading, red; gaming, blue. Asterisks mark significant within-group pre–post change (paired *t*-tests, false-discovery-rate-corrected across 22 tests for the 11 preregistered outcomes and across six tests for the two further AUT components; *$q < 0.05$, **$q < 0.01$, ***$q < 0.001$); $n = 75$ per group. The bottom box shows fluency (number of ideas) and words per idea, the components of the preregistered summed scores; mean originality per idea is shown as AUT originality. Raw means and SDs are given in Table 2 in the main text. AUT, Alternate Uses Task; RT, response time. Pre-test, first laboratory visit; post-test, second laboratory visit (median 28 days later); pre-test SD units, values divided by the standard deviation at the first visit (pooled across groups).

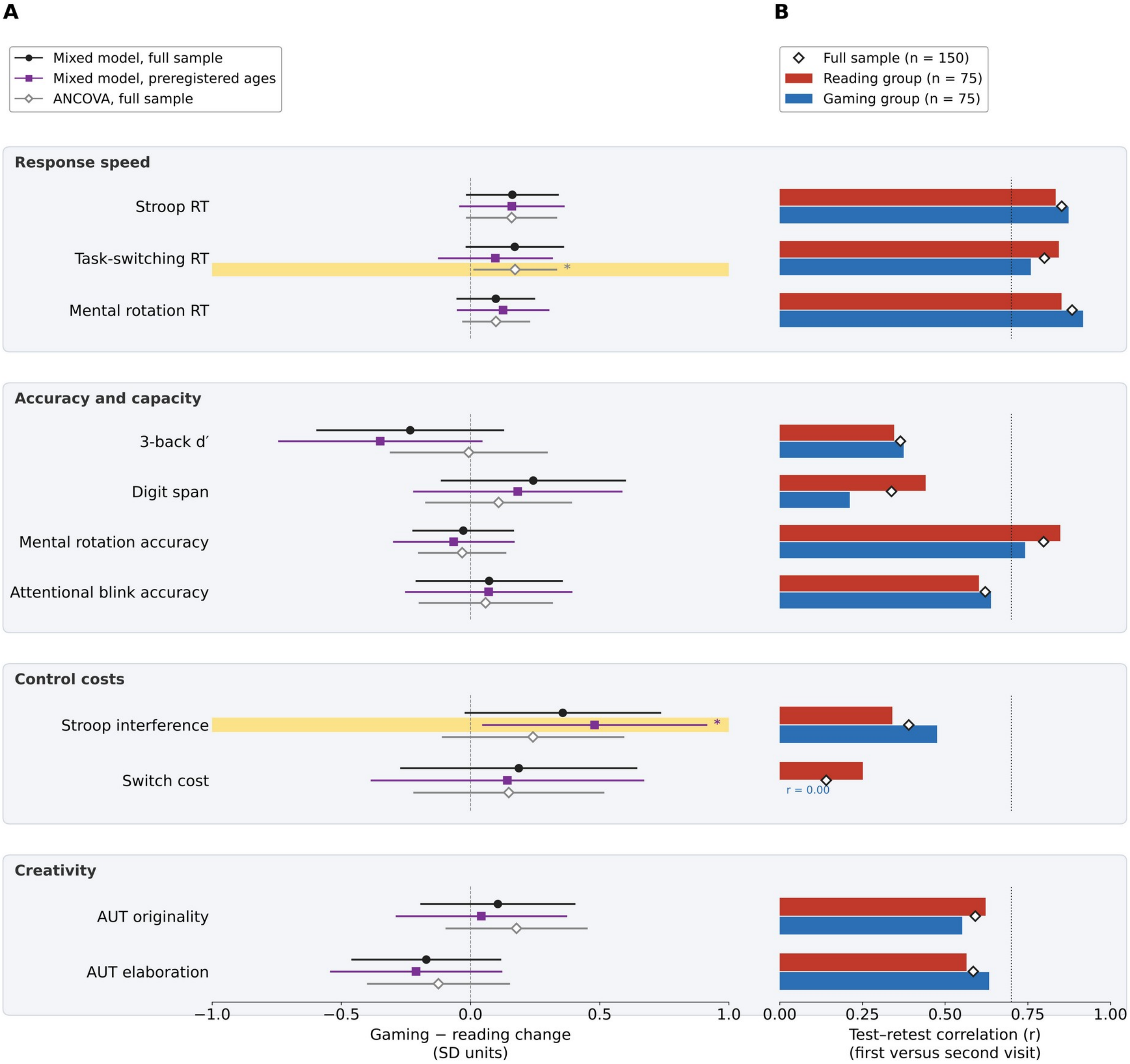


**Fig. S3. Robustness and reliability of the behavioral outcomes.** (**A**) Gaming − reading difference in change (pre-test SD units; 95% confidence intervals) from the preregistered mixed-effects model in the full sample (black circles; $n = 150$), the same model restricted to the preregistered age ranges of 18–26 and 60–80 years (purple squares; $n = 119$), and analysis of covariance (ANCOVA) of post-test scores adjusted for pre-test scores (grey diamonds; $n = 150$). Outcomes are oriented so that positive values favor gaming. Yellow shading and asterisks mark nominally significant estimates (*$P < 0.05$, uncorrected): Stroop interference in the preregistered age ranges and task-switching RT in ANCOVA. (**B**) Test–retest reliability: Pearson correlations between the scores at the first and second visits in the reading group (red bars; $n = 75$), the gaming group (blue bars; $n = 75$), and the full sample (open diamonds; $n = 150$). The dotted line marks $r = 0.70$. Values near zero are printed next to the bars (switch cost in the gaming group, $r = 0.00$). Boxes group the outcomes by domain; rows are shared between (**A**) and (**B**). RT, response time. Pre-test, first laboratory visit; post-test, second laboratory visit (median 28 days later); pre-test SD units, values divided by the standard deviation at the first visit (pooled across groups).

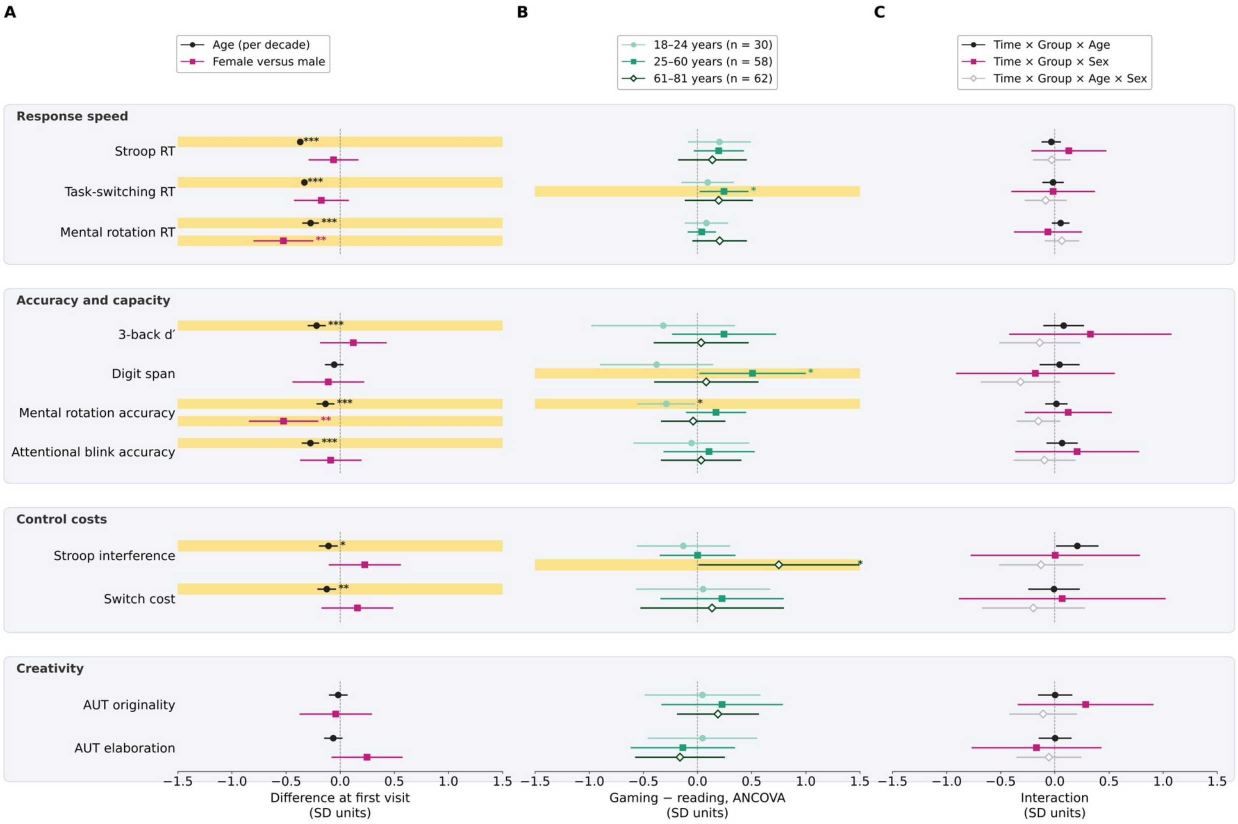



**Fig. S4. Age and sex.** (**A**) Differences at the first visit (pre-test SD units; 95% confidence intervals) associated with age (per decade; black circles) and sex (female versus male; magenta squares), controlling for education. Yellow shading and asterisks mark estimates that survived false-discovery-rate correction across the 11 outcomes (*$q < 0.05$, **$q < 0.01$, ***$q < 0.001$). (**B**) Intervention effects within age groups: group differences in post-test scores adjusted for pre-test scores (ANCOVA; full-sample pre-test SD units; 95% confidence intervals) in participants aged 18–24 (light green circles; $n = 30$), 25–60 (green squares; $n = 58$), and 61–81 years (dark green diamonds; $n = 62$). Yellow shading and asterisks mark nominally significant estimates (*$P < 0.05$, uncorrected). (**C**) Time × Group × Age (black circles), Time × Group × Sex (magenta squares), and Time × Group × Age × Sex (light grey diamonds) interactions from a combined linear mixed-effects model; no interaction survived correction. Outcomes are oriented so that positive values indicate better performance (**A**) or a larger benefit of gaming (**B** and **C**). Age is shown in black and sex in magenta throughout, and green shades mark age groups; all panels share the same horizontal scale. Boxes group the outcomes by domain; rows are shared across panels. In (**A**) and (**C**), $n = 148$ (86 female, 62 male); the two participants who reported another option were excluded. Not specified in the preregistration, except the age interaction. ANCOVA, analysis of covariance; RT, response time. Pre-test, first laboratory visit; post-test, second laboratory visit (median 28 days later); pre-test SD units, values divided by the standard deviation at the first visit (pooled across groups).

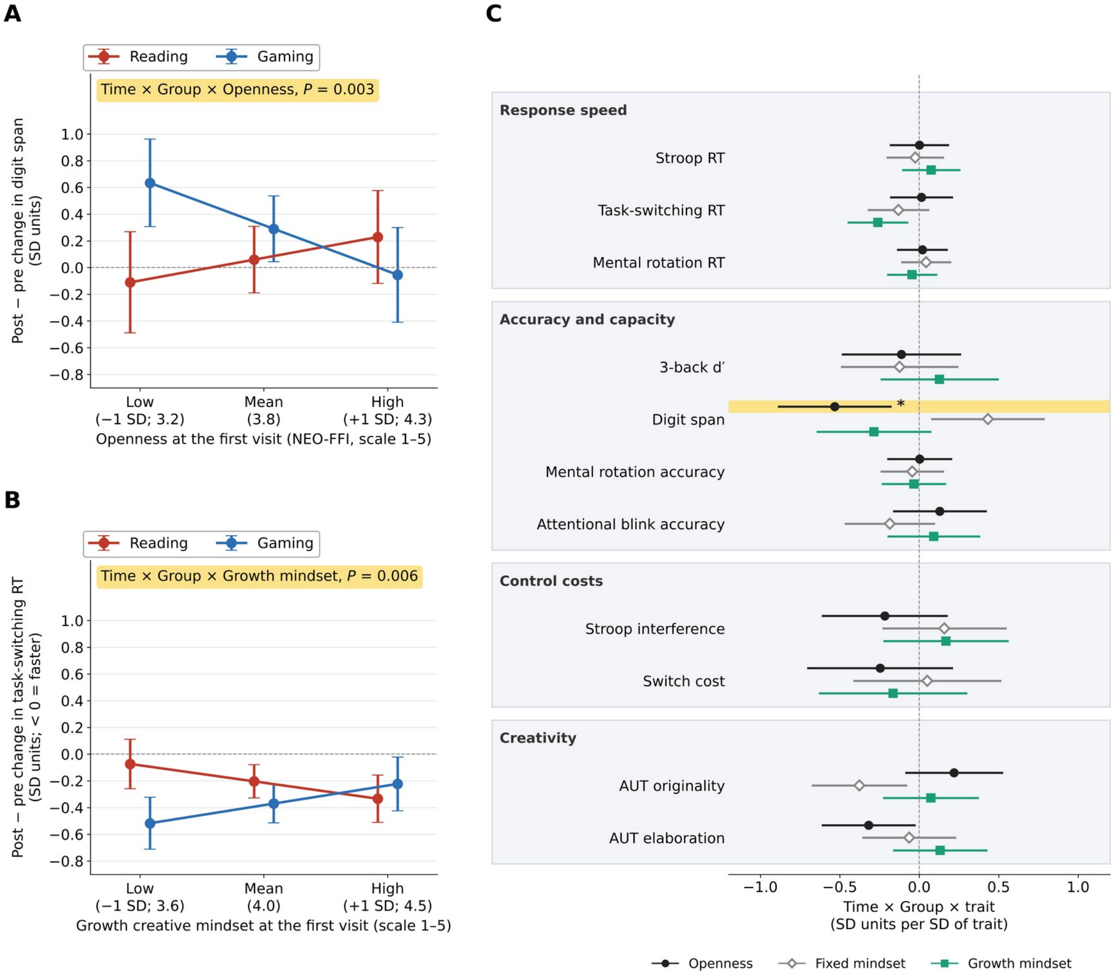



**Fig. S5. Moderation of intervention effects by openness and creative mindsets.** (**A**) Model-implied post − pre change in digit span (pre-test SD units; 95% confidence intervals) in the reading (red) and gaming (blue) groups at low (−1 SD), mean, and high (+1 SD) openness (NEO Five-Factor Inventory); values in parentheses give the corresponding scale scores. (**B**) The same for post − pre change in task-switching RT (negative values indicate faster responding at the second visit) at low, mean, and high growth creative mindset. Estimates are from group-specific least-squares regressions of change on the trait; highlighted $P$ values refer to the Time × Group × trait interaction from the linear mixed-effects model. (**A**) and (**B**) share the same vertical scale. Traits were assessed once, at the first visit, and served as baseline moderators. (**C**) Time × Group × trait interactions (pre-test SD units per SD of the trait; 95% confidence intervals) for openness (black circles), fixed mindset (grey diamonds), and growth mindset (green squares) across all 11 outcomes. Values above zero indicate a larger benefit of gaming at higher trait levels. Yellow shading and the asterisk mark the only estimate that survived false-discovery-rate correction across the 11 outcomes for each trait: the negative moderation of digit span by openness (*$q = 0.033$), shown in (**A**). The growth-mindset subscale of the German translation of the Creative Mindsets Scale had low internal consistency (Cronbach's $\alpha = 0.41$); no growth-mindset estimate survived correction (all $q \geq 0.064$). $n = 150$. RT, response time.

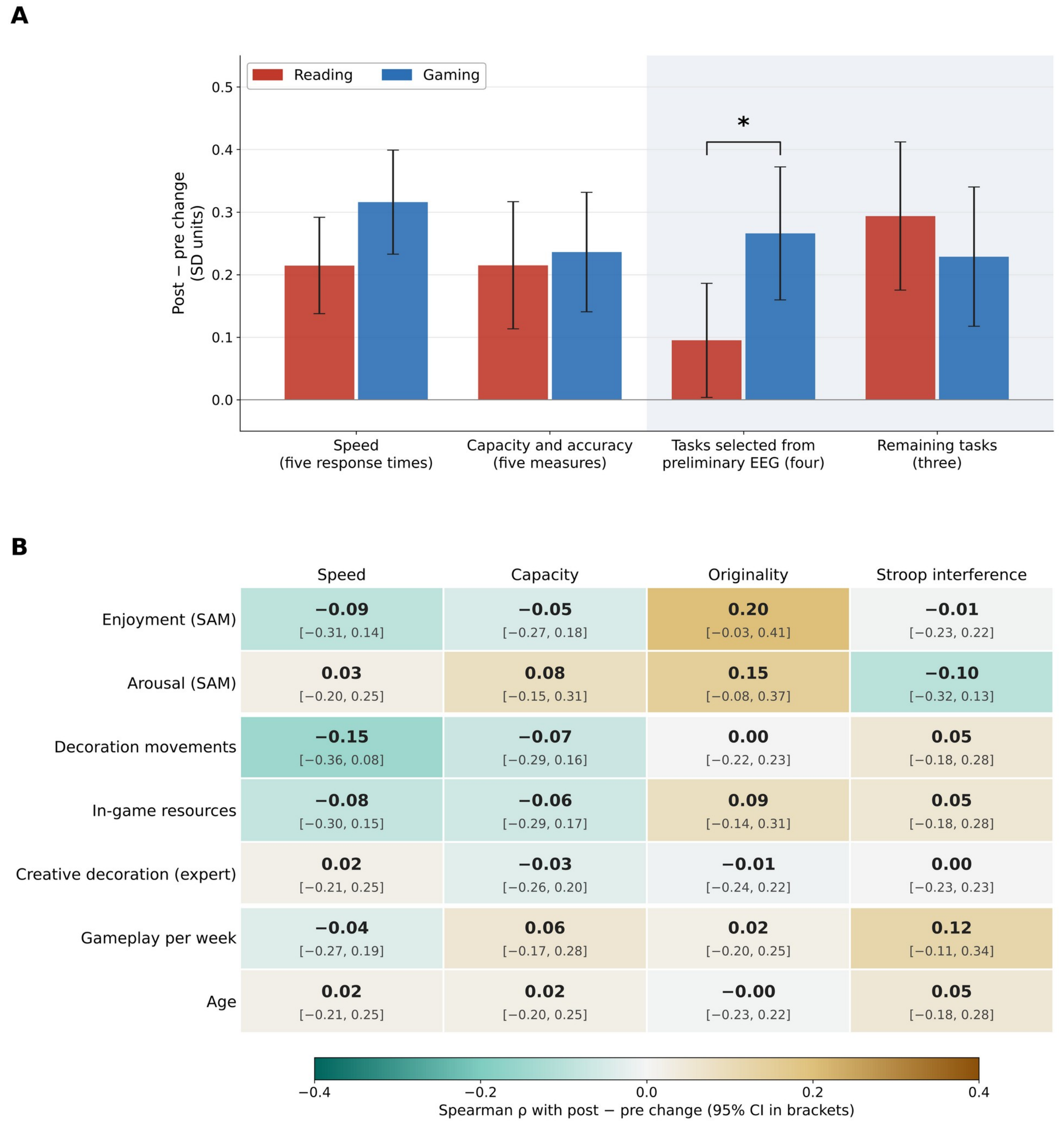


**Fig. S6. Composite outcomes and engagement.** (**A**) Mean post − pre change in composite outcomes (SD units, standardized to the pooled pre-test SD; 95% confidence intervals) in the reading (red) and gaming (blue) groups. The bracket and asterisk mark the only significant Time × Group effect (linear mixed-effects model; *$P < 0.05$). The speed composite averages Stroop, task-switching, mental rotation, 3-back, and attentional blink RTs (sign-reversed; higher values indicate faster responding). The capacity composite averages 3-back $d'$, digit span, and accuracy in mental rotation, attentional blink, and task switching. The two shaded composites combine the tasks selected from preliminary EEG analyses of unpreprocessed recordings (digit span, Stroop RT, task-switching RT, and originality) and the remaining tasks (3-back $d'$, mental rotation accuracy, and attentional blink accuracy). The EEG-selected composite ranked first among all 35 four-task composites of the seven primary task scores (selection-adjusted $P = 0.029$); the final EEG analyses did not support this selection. (**B**) Spearman correlations between engagement measures (rows) and post − pre change in the speed composite, the capacity composite, originality, and Stroop interference (columns; positive values for Stroop interference indicate more interference) in the gaming group ($n = 74–75$), with 95% confidence intervals in brackets. Rows are grouped into experience (Self-Assessment Manikin [SAM] ratings; enjoyment is the valence rating), in-game behavior, and gameplay and participant characteristics; gameplay per week is the logged dose. The color scale shows the size and sign of $\rho$. Expert-rated creative decoration was coded 0/1. No correlation reached $P < 0.05$ (all $P \geq 0.08$, uncorrected). Not specified in the preregistration. EEG, electroencephalography; RT, response time.

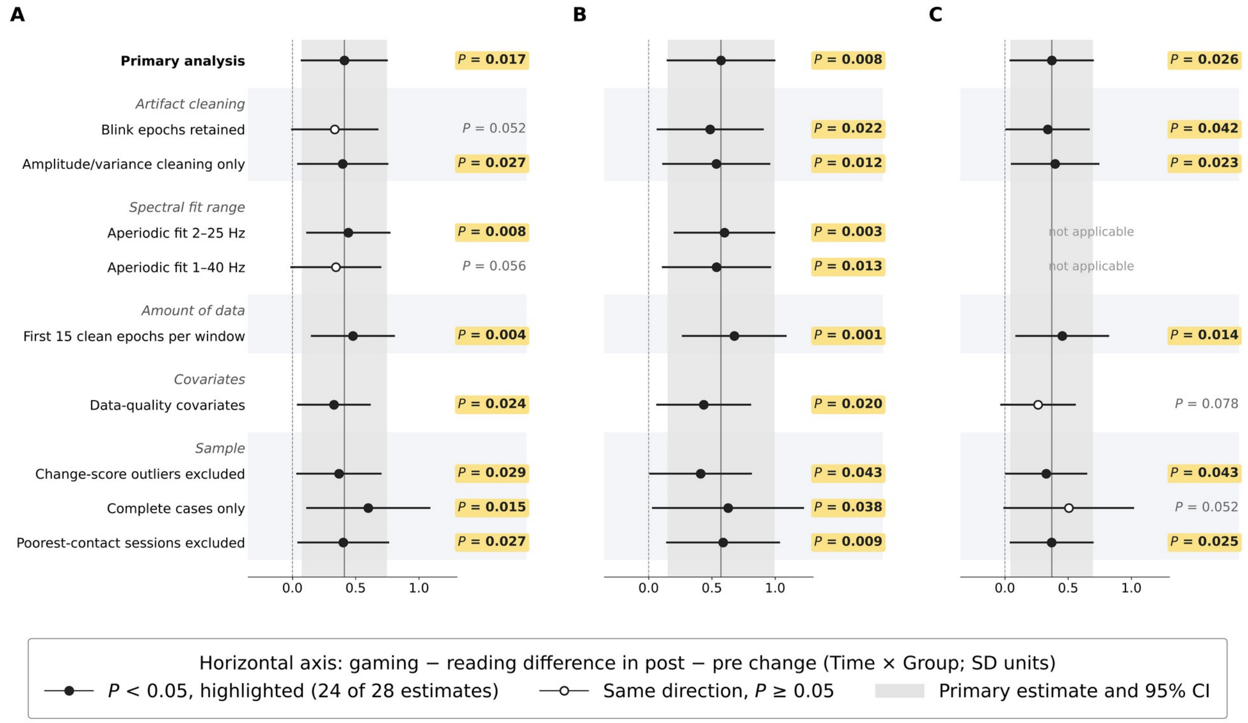



**Fig. S7. Robustness of the frontal EEG effects to cleaning and analysis choices.** Time × Group estimates (gaming − reading change, pre-test SD units; 95% confidence intervals) for the frontal aperiodic exponent (**A**), aperiodic offset (**B**), and Higuchi fractal dimension (**C**; sign reversed, so positive values indicate lower complexity after gaming than after reading), averaged across all task windows; all panels share the same horizontal scale. Specifications are grouped by type of analytic choice (italic labels and alternating shaded bands: artifact cleaning, spectral fit range, amount of data, covariates, and sample); the vertical line and grey band show the primary estimate and its 95% confidence interval. Rows show the primary analysis (full cleaning with blink epochs removed), the same cleaning with blink epochs retained, the initial cleaning based on amplitude and variance only, aperiodic fits over 2–25 Hz (excluding the muscle-dominated band) and 1–40 Hz, the first 15 clean epochs of each window (equal data per session), and the primary analysis adjusted for window-averaged data-quality measures (muscle power, blink rate, number of clean epochs, line-noise ratio, interpolated fraction, and drift). Three further rows show sample restrictions: exclusion of participants whose change score deviated by more than 3 SD from the mean (one to three participants per measure), participants with valid data in all eight windows at both sessions ($n = 84$), and exclusion of the 10% of sessions with the highest line-noise ratio (poorest electrode contact). Filled circles and highlighted $P$ values, $P < 0.05$ (24 of 28 estimates); open circles, same direction with $P \geq 0.05$. A permutation test of the primary estimates (1,000 random reassignments of group labels) gave $P = 0.024$

(exponent), $P = 0.010$ (offset), and $P = 0.023$ (fractal dimension); leaving out one task window at a time gave all $P \leq 0.032$. Spectral fit ranges do not apply to the fractal dimension. $n = 84–150$. EEG, electroencephalography.

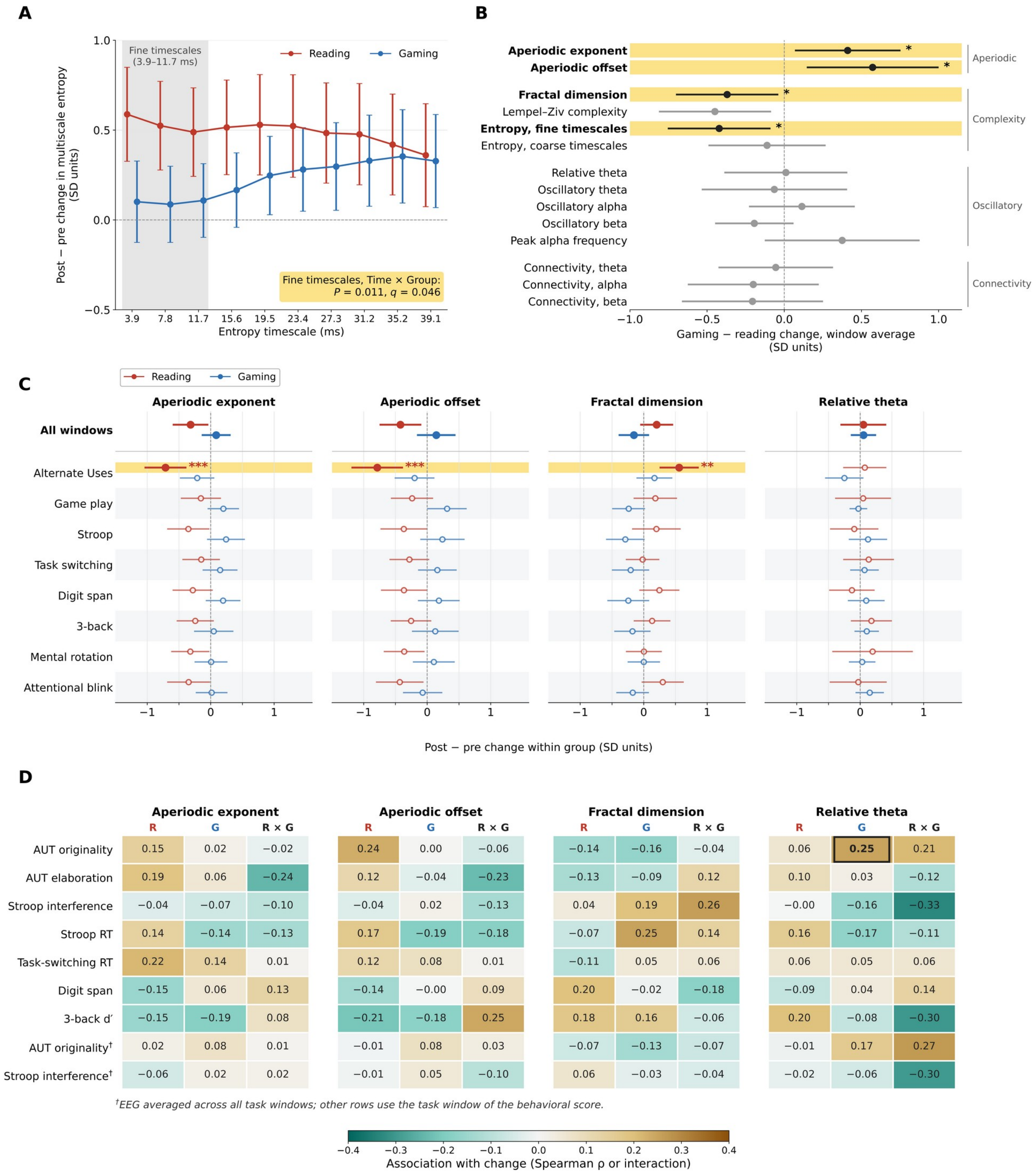



| | Aperiodic exponent | | | Aperiodic offset | | | Fractal dimension | | | Relative theta | | |
|---|---|---|---|---|---|---|---|---|---|---|---|---|
| | R | G | R × G | R | G | R × G | R | G | R × G | R | G | R × G |
| AUT originality | 0.15 | 0.02 | −0.02 | 0.24 | 0.00 | −0.06 | −0.14 | −0.16 | −0.04 | 0.06 | **0.25** | 0.21 |
| AUT elaboration | 0.19 | 0.06 | −0.24 | 0.12 | −0.04 | −0.23 | −0.13 | −0.09 | 0.12 | 0.10 | 0.03 | −0.12 |
| Stroop interference | −0.04 | −0.07 | −0.10 | −0.04 | 0.02 | −0.13 | 0.04 | 0.19 | 0.26 | −0.00 | −0.16 | −0.33 |
| Stroop RT | 0.14 | −0.14 | −0.13 | 0.17 | −0.19 | −0.18 | −0.07 | 0.25 | 0.14 | 0.16 | −0.17 | −0.11 |
| Task-switching RT | 0.22 | 0.14 | 0.01 | 0.12 | 0.08 | 0.01 | −0.11 | 0.05 | 0.06 | 0.06 | 0.05 | 0.06 |
| Digit span | −0.15 | 0.06 | 0.13 | −0.14 | −0.00 | 0.09 | 0.20 | −0.02 | −0.18 | −0.09 | 0.04 | 0.14 |
| 3-back d′ | −0.15 | −0.19 | 0.08 | −0.21 | −0.18 | 0.25 | 0.18 | 0.16 | −0.06 | 0.20 | −0.08 | −0.30 |
| AUT originality† | 0.02 | 0.08 | 0.01 | −0.01 | 0.08 | 0.03 | −0.07 | −0.13 | −0.07 | −0.01 | 0.17 | 0.27 |
| Stroop interference† | −0.06 | 0.02 | 0.02 | −0.01 | 0.05 | −0.10 | 0.06 | −0.03 | −0.04 | −0.02 | −0.06 | −0.30 |

*†EEG averaged across all task windows; other rows use the task window of the behavioral score.*



**Fig. S8. Secondary frontal EEG measures and brain–behavior associations.** (**A**) Mean standardized change (post − pre; 95% confidence intervals) in frontal multiscale sample entropy at each timescale (scales 1–10; 3.9–39.1 ms, as labeled on the axis) in the reading (red) and gaming (blue) groups. Grey shading marks the fine timescales (scales 1–3, 3.9–11.7 ms), and the highlighted label gives the Time × Group test for these scales ($n$ = 150). (**B**) Time × Group estimates (95% confidence intervals) for all frontal EEG measures, averaged across task windows and grouped into aperiodic parameters, complexity measures, oscillatory measures, and interhemispheric connectivity (weighted phase-lag index between AF7 and AF8). Yellow shading, bold labels, and asterisks mark estimates that survived correction within each family of measures (*$q < 0.05$); grey estimates did not. (**C**) Mean post − pre change (pre-test SD units; 95% confidence intervals) in each frontal measure in the reading (red) and gaming (blue) groups, averaged across all windows (top row, filled circles) and within each task window (open circles; filled when significant). Yellow shading and asterisks mark significant within-group changes (**$q < 0.01$, ***$q < 0.001$; paired *t*-tests, false-discovery-rate-corrected across the eight tests of each window); $n$ = 56–72 per group and window. (**D**) All 108 brain–behavior tests. Each cell gives the association between change in a frontal EEG measure (column groups) and standardized change in a behavioral score (rows); EEG was taken from the task window of that score or, for rows marked †, averaged across all windows. Associations are Spearman correlations in the reading (R) and gaming (**G**) groups and the Group × ΔEEG interaction from linear regression (R × G); the color scale shows their size and sign. The outlined cell marks the only nominal association (gaming group, AUT originality and relative theta, $P = 0.044$); no association survived correction across 36 tests (all $q \geq 0.73$). Reading, $n$ = 56–72; gaming, $n$ = 60–69 per window. The preregistration did not specify measures other than the aperiodic exponent, aperiodic offset, fractal dimension, and relative theta power. AUT, Alternate Uses Task; EEG, electroencephalography; RT, response time.

#### References (80–87)

References 1–79 are listed in the main text; references cited only in the Supplementary Materials are listed below.
